# Variable-length split-initiator HCR probe design for spatial gene-expression analysis in nervous systems

**DOI:** 10.64898/2026.12.19.775415

**Authors:** Takayuki Watanabe, Yusuke Tomina

## Abstract

Hybridization chain reaction (HCR) enables spatial visualisation of gene expression, but conventional fixed-length split-initiator probes can restrict probe availability depending on target sequence composition. Here, we developed Split Probe Designer (SPD), which independently adjusts target-binding arm lengths using predicted melting temperature (T_m_) and integrates genomic-specificity screening, secondary-structure evaluation and non-overlapping probe-pair selection. Across 478 genes from four species, allowing arm lengths of 21–29 nt increased selected probe-pair yield by 70.3% relative to fixed 25-nt arms under a common T_m_ criterion. Compared with conventional GC-guided fixed-length design, T_m_-constrained variable-length design also improved predicted thermodynamic uniformity within probe pairs, within probe sets and across genes. SPD-designed variable-length probes successfully detected transcripts encoding a *phenylalanine–tryptophan hydroxylase* homologue in whole-mount ganglia of *Hirudo verbana*, with a labelling pattern consistent with known serotonin-containing neurons. SPD expands the applicability of HCR-based spatial gene-expression analysis across diverse nervous systems. (145 words)

**Summary Statement:** Split Probe Designer improves HCR v3 split-initiator probe design by independently adjusting target-binding arm lengths, increasing the number of suitable probe pairs across diverse gene sequences.

## Introduction

The nervous system comprises diverse neuronal populations whose molecular identities and anatomical distributions contribute to the organisation of neural circuits. Mapping gene expression within intact neural tissues provides a way to relate neuronal molecular characteristics to their anatomical locations. Such information is particularly useful for comparative studies of nervous systems across species, including animals for which spatial molecular resources remain limited. A practical requirement is the ability to visualise transcripts from genes with diverse functions and sequence compositions in preserved neural preparations.

In situ hybridization (ISH) enables nucleic acids to be detected in their native tissue context (Gall and Pardue, 1969). Non-radioactive labelling and fluorescence-based approaches subsequently facilitated RNA localisation and multiplexed detection (Tautz and Pfeifle, 1989; Singer and Ward, 1982; Levsky et al., 2002). Detecting low-abundance transcripts while maintaining low background and tissue morphology nevertheless remains challenging. Hybridization chain reaction (HCR), based on the programmed assembly of metastable DNA hairpins (Dirks and Pierce, 2004), was adapted for multiplexed in situ RNA imaging (Choi et al., 2010).

In early in situ HCR implementations, a single nonspecifically bound probe could initiate amplification. Choi et al. (2018) introduced split-initiator HCR v3, in which two probes bind adjacent regions of the target RNA and jointly form the amplification initiator, suppressing amplification from isolated nonspecific probe binding. Tsuneoka and Funato (2020) subsequently developed a short-hairpin implementation that reduced oligonucleotide synthesis costs and enabled sensitive RNA detection under conditions that can preserve tissue morphology and antigenicity.

Multiple probe pairs are generally used per RNA target to obtain detectable signals. Choi et al. (2018) recommended 20 pairs for quantitative HCR and at least 25 for digital HCR, while the ISHpalette probe-design guide recommends approximately 20 pairs (Nepa Gene, Chiba, Japan); these are practical design targets rather than absolute detection thresholds. Conventional split-initiator designs employ two 25-nucleotide target-binding arms separated by a 2-nucleotide gap (Choi et al., 2018). The short-hairpin approach of Tsuneoka and Funato (2020) also used fixed-length binding regions and recommended 45–55% GC content. However, GC content varies among species, genes and regions within individual coding sequences (CDSs), as documented in insects (Kyriacou et al., 2024) and vertebrates (Figuet et al., 2015). Consequently, applying uniform GC-content criteria to fixed-length binding regions can limit the number of suitable probe pairs for some target sequences. Although computational tools have facilitated split-initiator HCR probe design (Elagoz et al., 2022; Olivares-Abril et al., 2024), their published implementations do not systematically explore independent combinations of adjacent binding-region lengths. Because duplex stability depends on both arm length and nucleotide sequence, GC content alone provides an incomplete measure of thermodynamic suitability.

To address this limitation, we developed Split Probe Designer (SPD), which independently varies the lengths of two adjacent target-binding arms and evaluates their predicted melting temperatures (T_m_). Using T_m_ as a common design criterion allows arms of different lengths to be evaluated on the same thermodynamic basis. SPD integrates variable-length candidate generation, genomic-specificity screening, secondary-structure evaluation and selection of non-overlapping probe pairs. We evaluated this design strategy by comparing GC composition, T_m_-compatible binding positions and selected probe-pair yields across genes from four species: the mouse *Mus musculus*, fruit fly *Drosophila melanogaster*, medicinal leech *Hirudo verbana*, and two-spotted cricket *Gryllus bimaculatus*. We additionally compared a T_m_-constrained variable-length strategy with a conventional GC-guided fixed-length strategy to assess predicted T_m_ uniformity within pairs and probe sets and across genes. We also examined the use of SPD-designed probes targeting a *phenylalanine–tryptophan hydroxylase (TpH)* homologue in whole-mount segmental ganglia of *H. verbana*.

## Materials and Methods

### Reference genome sequences and gene annotations

Reference genome sequences and gene annotations were obtained for four species: *M. musculus* (GRCm39, NCBI RefSeq GCF_000001635.27, annotation release RS_2024_02), *D. melanogaster* (FlyBase release FB2026_03, r6.69), *H. verbana* (Hverb_1.0, Figshare 32880206.v1; Tomina et al., 2026), and *G. bimaculatus* (Gbim_v2.2, Figshare 30472754.v1). One representative coding sequence (CDS) was retained per annotated gene. Representative CDSs were selected using species-specific criteria based on annotation status, sequence quality, CDS completeness, transcript support and CDS length. RefSeq Select and annotated canonical transcripts were prioritised in mouse and *Drosophila*, respectively, whereas existing representative CDSs were retained for *Hirudo*. Sequence-based analyses were restricted to regions containing only A, C, G, and T nucleotides.

### Selection of gene sets for comparative analyses

Single-copy orthologues shared among the four species were identified using Benchmarking Universal Single-Copy Orthologues (BUSCO) v6.0.0 (Tegenfeldt et al., 2025) in protein mode with the metazoa_odb12 dataset (Supplementary Table S1). BUSCO markers classified as complete and single-copy in all four species were retained when their corresponding CDSs could be identified. This procedure identified 553 shared single-copy orthologues, comprising 2,212 CDSs across the four species.

Neurobiology-related genes were identified using a curated reference panel comprising 98 functional groups (Supplementary Table S2). Protein sequences from mouse and *Drosophila* were used as queries in DIAMOND v2.1.8 (Buchfink et al., 2021) blastp searches (very-sensitive mode; E-value ≤ 1 × 10□³) against the full protein isoform collections of *Hirudo* and *Gryllus*. Candidate sequences were subsequently searched against the mouse and *Drosophila* proteomes to assess reciprocal sequence similarity. Gene family assignments were based on sequence similarity, reciprocal search results, and conserved protein domains identified using Pfam gathering thresholds. Where necessary, assignments were further supported by focused domain phylogenies. Multiple paralogues were retained without requiring one-to-one orthology, and candidates supported only at the broader structural-family level were included. The resulting panel comprised 1,546 genes.

The two gene sets comprised 3,758 CDS entries, including 14 shared between them, yielding 3,744 unique CDSs for the analysis of potential probe-binding positions.

### GC-content analysis and determination of the reference T_m_ range

Whole-CDS GC content was calculated as the percentage of G and C bases among A, C, G, and T bases. Local GC content was calculated using 25-nt windows at 1-nt intervals; windows containing non-ACGT nucleotides were excluded. Following the ISHpalette recommendation (Nepa Gene), 45–55% GC was used as a reference criterion, corresponding to 12 or 13 G/C nucleotides (48% or 52%) in a 25-nt window. For each CDS, the proportion of GC-compatible windows was calculated among valid windows.

Whole-CDS GC-content distributions were examined across all representative CDSs from the four species. The relationship between whole-CDS GC content and the proportion of GC-compatible windows was analysed separately for conserved single-copy genes and neurobiology-related genes.

To establish a reference T_m_ range for comparative probe design, we extracted 25-nt windows containing 12 or 13 G/C nucleotides from CDSs of the four species and calculated their predicted DNA/DNA duplex T_m_ values using Primer3. The resulting distribution was weighted equally across species, across genes containing qualifying windows within each species, and across qualifying windows within each gene. Based on the weighted 5th and 95th percentiles of the T_m_ distribution, we established a reference range of 61.5–66.5°C for probe design.

T_m_ values were calculated using primer3-py v2.2.0 (Koressaar and Remm, 2007; Untergasser et al., 2012), applying the SantaLucia nearest-neighbour model (SantaLucia, 1998) with salt corrections. Calculations assumed 50 mM monovalent ions, 1.5 mM divalent ions, 0.6 mM dNTPs, and 50 nM DNA, with DMSO and formamide concentrations set to zero. These T_m_ values were used as a standardised thermodynamic criterion for probe design rather than as estimates of absolute melting temperatures under the experimental DNA/RNA hybridization conditions.

### Analysis of T_m_-compatible probe-binding positions

To examine how target-binding-region length affects the availability of potential HCR probe-pair binding sites, candidate pairs were generated along each CDS with a 2-nt gap separating adjacent target-binding arms. Three design strategies were compared: fixed-length design, in which both binding regions were 25 nt long; symmetric variable-length design, in which both regions had equal lengths ranging from 21 to 29 nt; and asymmetric variable-length design, in which the two lengths were independently varied from 21 to 29 nt. Lengths were varied in 1-nt increments, and all arm-length combinations were evaluated at each potential binding position, provided that both binding regions contained only unambiguous nucleotides (A, C, G, and T).

A candidate pair satisfied the primary thermodynamic criterion when both binding regions had predicted T_m_ values between 61.5 and 66.5°C. In a separate, more stringent comparison, the T_m_ values of the two regions were additionally required to differ by no more than 2°C.

For each gene, we counted the target positions at which two adjacent binding regions could form a candidate probe pair satisfying the specified T_m_ criterion. Positions were distinguished by the location of the intervening 2-nt gap and counted only once, even when multiple combinations of arm lengths qualified. Counts were normalised per 1,000 nt of the original CDS. These potentially overlapping candidate positions were distinct from the final non-overlapping probe pairs selected by SPD.

### Split Probe Designer implementation

#### Software architecture and interfaces

SPD was implemented in Python with graphical and non-interactive command-line interfaces sharing a common design module. Target sequences are provided in FASTA format or validated request records. Users specify arm-length ranges and design parameters; SPD returns selected probe pairs, complete P1/P2 oligonucleotide sequences and associated screening and scoring information. The graphical interface allows adjustment of the relative weights of the three scoring components.

Supplementary Table S4 summarises the configurable parameters, default values and fixed computational settings of SPD v2.0.0. Study-specific settings are described below under Comparative probe-design analyses.

#### Candidate generation and sequence filtering

SPD enumerates target anchors and independently varies left- and right-arm lengths within the specified bounds around a configurable gap. Candidate arms are reverse complements of their target regions. Sequence filters assess canonical nucleotides, GC content, homopolymers, tandem repeats and dinucleotide entropy; optional excluded regions are also respected.

Complete P1 and P2 oligonucleotides are assembled with the corresponding split-initiator adaptors.

#### Staged genomic-specificity and thermodynamic screening

SPD first screens candidate anchor tiles using Bowtie2 (Langmead and Salzberg, 2012). For Bowtie2-passing anchors, a preliminary Primer3 arm-T_m_ calculation removes pairs with valid finite T_m_ values outside the specified acceptance interval.

Candidates with unavailable preliminary T_m_ values proceed to subsequent evaluation. Remaining arms are screened with BLASTN (Camacho et al., 2009), and qualifying genomic loci are distinguished by reference sequence, interval and strand. Candidates with more than the permitted number of qualifying loci are excluded; indeterminate specificity results prevent candidate acceptance.

#### Detailed thermodynamic evaluation and candidate scoring

Candidates passing genomic specificity screening undergo detailed Primer3 evaluation of arm T_m_, self-complementarity, hairpin stability and between-arm interactions. The detailed arm T_m_ values are used to determine whether both arms satisfy the specified T_m_ acceptance criterion. Candidates with missing or invalid required measurements are excluded. Each candidate probe pair is evaluated using three scoring components: T_m_ suitability, thermodynamic interaction quality and sequence complexity.

T_m_ suitability evaluates how closely the T_m_ of each target-binding arm matches the preferred T_m_. The score is set to 1 at the preferred T_m_ and decreases linearly to 0 at either boundary of the specified T_m_ acceptance range. The mean score of the two arms is used as the T_m_ suitability score (q_T_). No separate constraint on the T_m_ difference between the two arms is imposed.

Thermodynamic interaction quality evaluates the potential for undesirable secondary structures and interactions between the two arms. Eight thermodynamic temperature metrics returned by Primer3 are summed directly: self-complementarity at any position and at the 3′ end, and hairpin stability for each arm, together with between-arm complementarity at any position and at the 3′ end. The interaction quality score (q_P_) is calculated as 1 − P/150, where P is the sum of these eight values and 150 is the normalisation reference used in this study.

Sequence complexity is evaluated using base-2 Shannon entropy calculated from the relative frequencies of the 16 possible dinucleotides in each arm, counting overlapping adjacent dinucleotides. In this study, arms with entropy below 1.50 bits were excluded. Entropy values were normalised linearly so that 1.50 bits corresponded to a score of 0 and the theoretical maximum of 4 bits corresponded to a score of 1. The mean score of the two arms was used as the sequence complexity score (q_H_).

All three component scores are constrained to the range of 0–1, and their relative weights are configurable in SPD. Equal weights were used in this study, giving the final candidate score (S):

S = 100(q_T_ + q_P_ + q_H_)/3

Higher candidate scores therefore indicate closer agreement with the preferred T_m_, lower predicted thermodynamic interaction metrics and greater sequence complexity.

#### Non-overlapping probe-pair selection

Each candidate occupies the target interval spanning both arms and the gap. These intervals are closed and compatible only when the end of one precedes the start of the other. Weighted interval scheduling selects the non-overlapping set maximising the sum of candidate scores, without an upper limit on pair count.

#### Secondary-structure evaluation and reselection

When enabled, secondary-structure screening evaluates complete P1 and P2 oligonucleotides using RNAfold (Lorenz et al., 2011) or RNAstructure (Reuter and Mathews, 2010). Rejected pairs are removed from the candidate pool and selection is repeated until the selected set passes. Structure-adjusted scores may be reported but do not determine the interval-scheduling objective.

### Comparison with existing HCR probe-design tools

Four publicly available split-initiator HCR probe-design tools were compared with SPD v2.0.0 using their published descriptions and version-specific public source implementations (Table 1): HCRv3_probe_design v0.3.0, Easy_HCR (publication-era implementation), HCRProbeDesign 0.3.5 and hcr-prober v1.13.3. Features were classified as implemented (Yes), not implemented (No), or supported only in specified execution paths or configurations (Conditional). The comparison assessed functionality rather than comparative design performance.

**Table 1.**
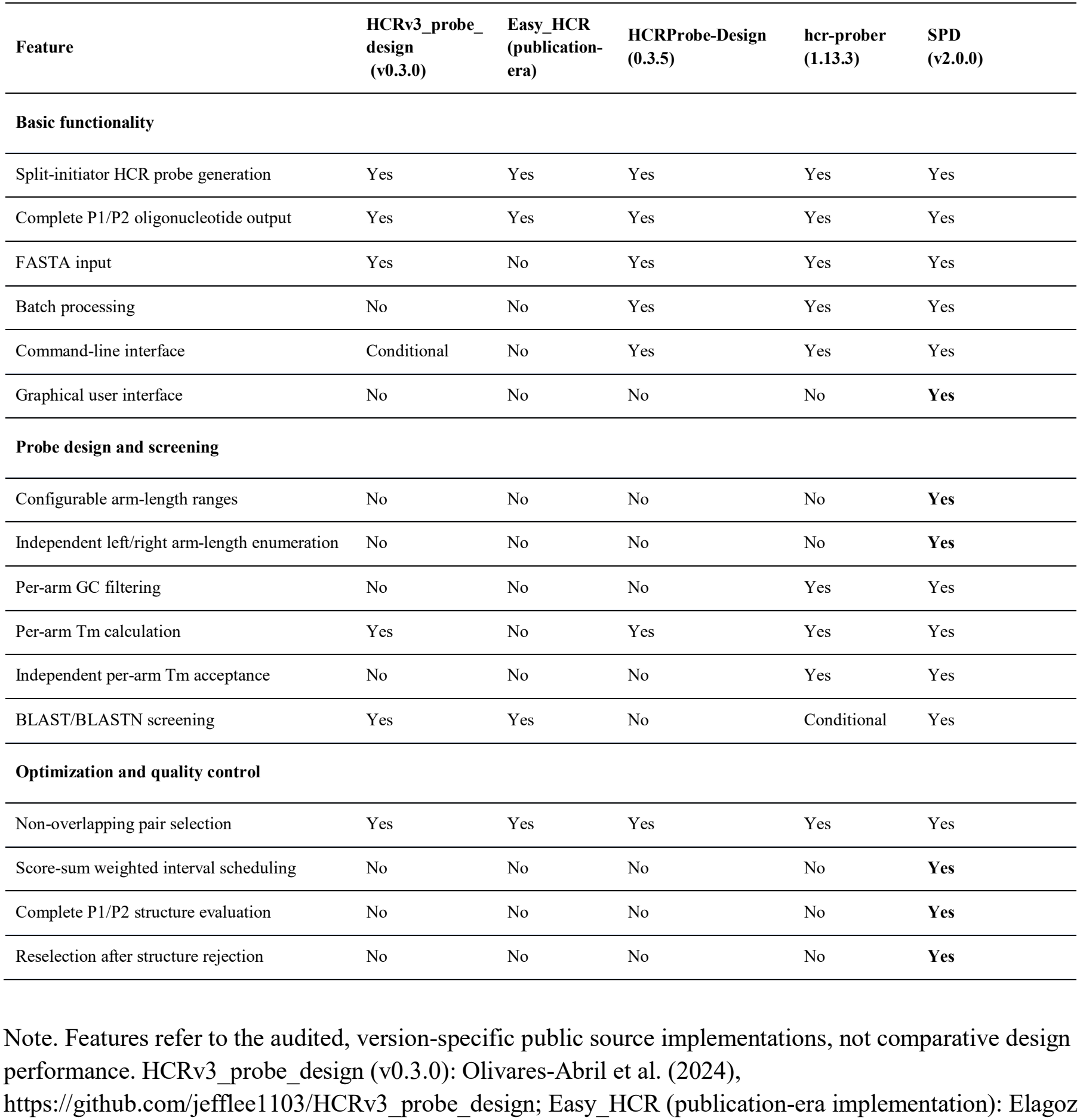
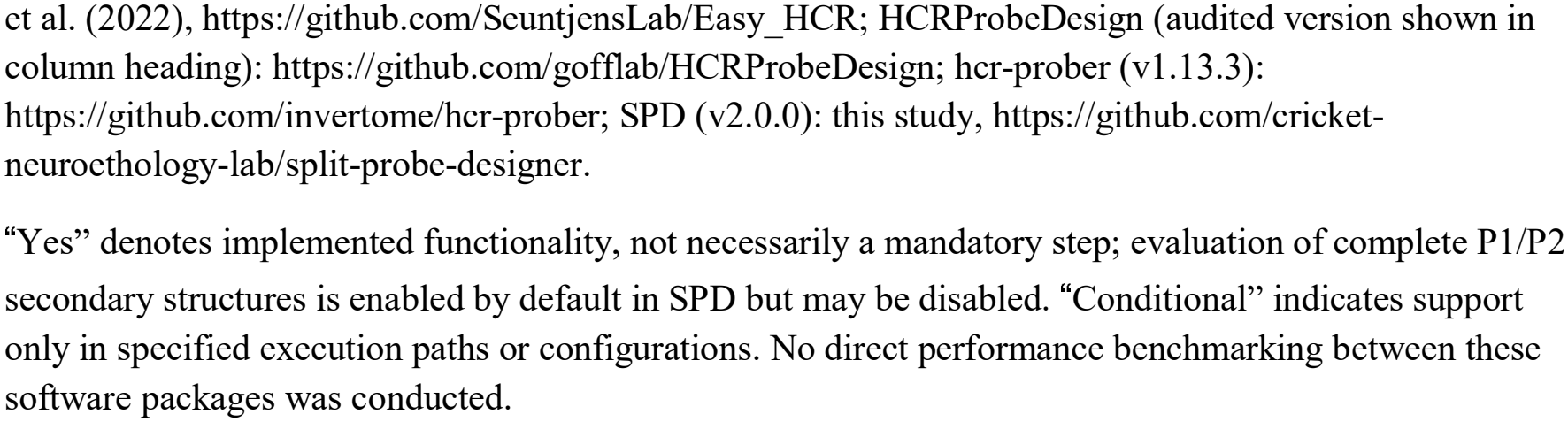
Comparison of computational features among publicly available split-initiator HCR probe-design tools.

| **Feature** | **HCRv3_probe_design<br>(v0.3.0)** | **Easy_HCR<br>(publication-era)** | **HCRProbe-Design<br>(0.3.5)** | **hcr-prober<br>(1.13.3)** | **SPD<br>(v2.0.0)** |
|---|---|---|---|---|---|
| **Basic functionality** |  |  |  |  |  |
| Split-initiator HCR probe generation | Yes | Yes | Yes | Yes | Yes |
| Complete P1/P2 oligonucleotide output | Yes | Yes | Yes | Yes | Yes |
| FASTA input | Yes | No | Yes | Yes | Yes |
| Batch processing | No | No | Yes | Yes | Yes |
| Command-line interface | Conditional | No | Yes | Yes | Yes |
| Graphical user interface | No | No | No | No | **Yes** |
| **Probe design and screening** |  |  |  |  |  |
| Configurable arm-length ranges | No | No | No | No | **Yes** |
| Independent left/right arm-length enumeration | No | No | No | No | **Yes** |
| Per-arm GC filtering | No | No | No | Yes | Yes |
| Per-arm Tm calculation | Yes | No | Yes | Yes | Yes |
| Independent per-arm Tm acceptance | No | No | No | Yes | Yes |
| BLAST/BLASTN screening | Yes | Yes | No | Conditional | Yes |
| **Optimization and quality control** |  |  |  |  |  |
| Non-overlapping pair selection | Yes | Yes | Yes | Yes | Yes |
| Score-sum weighted interval scheduling | No | No | No | No | **Yes** |
| Complete P1/P2 structure evaluation | No | No | No | No | **Yes** |
| Reselection after structure rejection | No | No | No | No | **Yes** |

Note. Features refer to the audited, version-specific public source implementations, not comparative design performance. HCRv3\_probe\_design (v0.3.0): Olivares-Abril et al. (2024), https://github.com/jefflee1103/HCRv3\_probe\_design; Easy\_HCR (publication-era implementation): Elagoz et al. (2022), https://github.com/SeuntjensLab/Easy\_HCR; HCRProbeDesign (audited version shown in column heading): https://github.com/gofflab/HCRProbeDesign; hcr-prober (v1.13.3): https://github.com/invertome/hcr-prober; SPD (v2.0.0): this study, https://github.com/cricket-neuroethology-lab/split-probe-designer.
“Yes” denotes implemented functionality, not necessarily a mandatory step; evaluation of complete P1/P2 secondary structures is enabled by default in SPD but may be disabled. “Conditional” indicates support only in specified execution paths or configurations. No direct performance benchmarking between these software packages was conducted.

### Comparative probe-design analyses

#### GC-stratified gene selection

To evaluate final probe-pair yields across different sequence compositions, we stratified the neurobiology-related genes by whole-CDS GC content and local GC heterogeneity. Eligibility required a precise neurobiology classification and a thermodynamically eligible representative CDS with valid start and stop codons, a length divisible by three, only unmasked A/C/G/T bases and no internal stop codon. Eligible gene pools comprised 617 mouse, 352 *Drosophila*, 351 *Hirudo* and 219 *Gryllus* genes. In total, 1,539 of the 1,546 genes were eligible. Within each species, the 20th and 80th percentiles of whole-CDS GC content were calculated using the Hyndman–Fan Type-7 definition, and local GC heterogeneity was measured as the population standard deviation of GC percentages across valid 25-nt windows at 1-nt intervals, with the species-specific 80th percentile defining the threshold. Genes were assigned in order to Heterogeneous-GC (local heterogeneity ≥80th percentile), Low-GC (whole-CDS GC ≤20th percentile), High-GC (whole-CDS GC ≥80th percentile) or Intermediate categories.

Within each species, genes in the Heterogeneous-GC, Low-GC and High-GC categories were selected deterministically using a hash-based ordering of gene identifiers. The first 40 genes in each category, or all genes when fewer were available, were retained, yielding 478 genes (120 each from mouse, *Drosophila* and *Hirudo*, and 118 from *Gryllus*, for which only 38 High-GC genes were available). Gene identities, GC characteristics and design outcomes are provided in Supplementary Table S2.

#### Probe-design configurations and screening parameters

To compare final probe-pair yields, we ran SPD v2.0.0 through its command-line interface for each of 478 genes under three conditions: fixed 25-nt arms (FIXED25), independently varied 23–27-nt arms (VAR23–27), and independently varied 21–29-nt arms (VAR21–29). The three configurations shared a 2-nt gap, 1-nt step, 61.5–66.5°C arm-T_m_ acceptance interval, and the principal sequence, genomic-specificity and secondary-structure screening criteria described below. No independent between-arm T_m_-difference filter was applied.

Sequence filters required GC fractions of 0.40–0.65, homopolymers of at most four nucleotides, dinucleotide entropy ≥1.50 bits, and exclusion of 2-mer repeats occurring at least four times and 3-/4-mer repeats occurring at least three times. The preferred T_m_ was 64.0°C. Primer3 calculations used the chemistry and thermodynamic models specified above for determination of the reference T_m_ range. The three score components had equal weights.

Bowtie2 used -k 2 --end-to-end --very-sensitive --no-unal; at most one returned alignment per candidate anchor tile was permitted. BLASTN used blastn-short, at least 85% identity and 100% query coverage, with dust and soft masking disabled and up to 10,000 returned target sequences. Each arm was required to have at most one qualifying returned genomic locus. For eight of the 1,434 gene-by-design conditions in Figure 3, a conservative specificity policy classified candidates with overlapping non-identical genomic intervals as rejected rather than indeterminate. Complete P1/P2 sequences were screened using RNAfold (--noPS -P DNA -T 37.00); the self-structure score was |min(0, MFE)| (kcal mol−1), rounded to four decimal places, where MFE is the minimum free energy. Scores ≥3 generated warnings, and a score ≥8 for either oligonucleotide led to pair rejection and reselection. RNAstructure was not used in these analyses.

For each gene, the number of selected non-overlapping probe pairs was recorded under each design configuration. Probe-pair density was calculated as the number of selected pairs per 1,000 nt of the corresponding CDS. Genes for which no probe pairs were selected were retained with a density of zero.

#### Comparison with a conventional GC-guided fixed-length design

For the additional comparison, a fixed 25/25-nt design with a GC-content range of 45–55% was used to approximate conventional GC-guided probe design within SPD. The predicted arm-T_m_ acceptance range was widened to 55–70°C to reduce the exclusion of GC-compatible candidates by a narrow T_m_ filter. T_m_ screening and T_m_-dependent scoring remained enabled, and this configuration was not intended to reproduce any external probe-design tool exactly. The preferred T_m_ and absence of a pair-count cap were unchanged. The same genomic-specificity screening, secondary-structure evaluation and non-overlapping selection workflow was used for the 478 genes. Results for the variable-length design (21–29-nt arms, 40–65% GC and T_m_ 61.5–66.5°C) were obtained from the original comparative analysis. Because the two configurations differed in arm-length range, GC-content criteria and T_m_ acceptance range, this comparison evaluated their combined effects rather than the effect of arm-length variation alone.

#### Probe placement along serotonin biosynthesis-related genes

Probe placement was compared for four serotonin biosynthesis-related genes (*tryptophan hydroxylase* (*TrH*) and *phenylalanine–tryptophan hydroxylase* (*TpH*)): HVER_003232 and HVER_015830 in *Hirudo*, and Gbim.chr9G0003000 and Gbim.chrXG0012800 in *Gryllus* (Figure 4).

For the cricket *TrH*/*TpH* gene-model correspondence used in Figure 4, the original GenBank records AB618095.1, AB626809.1 and AB618096.1 (Watanabe et al., 2011) were compared with the Gbim_v2.2 CDS, protein, gene annotation and genome sequences using sequence alignment and splice-aware genome mapping.

The short *TrH* CDS AB618095.1 aligned over its complete 1,617-nt length to Gbim.chr9G0003000.1 (1,611/1,617 identical nucleotides; 99.629% identity). All six differences were synonymous, and the 538-aa translations were identical. The long *TrH* isoform AB626809.1 mapped to the same chr9 locus and contained an additional genome-supported, in-frame 117-nt exon encoding 39 amino acids; this isoform is absent from the current Gbim_v2.2 annotation. The *TpH* CDS AB618096.1 matched Gbim.chrXG0012800.1 exactly across 1,368 nt, with identical 455-aa translations. Independent genome-wide alignments found no competing near-full-length locus. Figure 4 therefore uses the currently annotated short *TrH* isoform and the matching *TpH* gene; the long *TrH* isoform was not included in its CDS-restricted probe-placement analysis. Fixed 25-nt arms and independently variable 21–29-nt arms were compared. Probe design used the same design parameters and screening, scoring and selection procedures as the corresponding FIXED25 and VAR21–29 configurations in the 478-gene comparison (Figure 3). Selected pairs were plotted along CDS coordinates, with each interval spanning both arms and the intervening 2-nt gap. Local GC content was calculated using 25-nt windows at 1-nt intervals.

### Statistical analysis and data visualisation

Genes were treated as observational units throughout the computational analyses. Gene-level bootstrap sampling was stratified by the 12 species-by-GC-category groups, preserving the original stratum sizes for each analysis.

#### Descriptive analyses of GC composition and T_m_-compatible positions

Whole-CDS GC content and the proportion of GC-compatible 25-nt windows were summarised across genes. Within-gene differences in T_m_-compatible position density were summarised descriptively without inferential tests. Retention under the additional T_m_-matching criterion was calculated only for genes with at least one position satisfying the primary criterion.

#### Comparison of final probe-pair densities

Final selected probe-pair densities were compared across FIXED25, VAR23–27 and VAR21–29 for the same 478 genes using a Friedman test, followed by three paired, two-sided Wilcoxon signed-rank tests with Holm adjustment. Kendall’s W was reported as an effect-size measure for the Friedman test. Effect sizes for pairwise comparisons were expressed as median within-gene differences in probe-pair density, with 95% percentile bootstrap confidence intervals calculated from 10,000 gene-level replicates (random seed 20261022).

#### Comparison of probe-pair yield and arm-T_m_ dispersion

Final selected pair counts were compared for all 478 paired genes. The sample standard deviation of predicted arm T_m_ values pooled within each gene and the gene-level mean absolute T_m_ difference between the two arms of each pair were compared for the 465 genes with defined values under both strategies; missing measurements were not assigned zero.

Descriptive distributions were based on all genes with defined measurements under each strategy, whereas paired comparisons were restricted to genes with defined measurements under both strategies. For each of the three endpoints, paired differences were defined as variable-length minus fixed-length. Two-sided paired Wilcoxon signed-rank tests used the asymptotic normal approximation without continuity correction, excluded zero differences and assigned average ranks to ties (SciPy v1.15.3). The three p-values were adjusted using Holm’s step-down method. Median paired differences were reported with 95% percentile bootstrap confidence intervals from 20,000 gene-level replicates (random seed 20261028). These intervals describe uncertainty under the specified stratified resampling procedure, rather than inference to all genes or species.

#### Between-gene similarity of arm-T_m_ distributions

For each gene and strategy, both final detailed Primer3 arm-T_m_ values from every selected probe pair defined an empirical arm-T_m_ distribution. Analysis was restricted to the 465 genes with at least one selected pair under both strategies. Exact 1-Wasserstein (W_1_) distances were calculated between the empirical distributions of each pair of distinct genes within the same species; these distances capture differences in distribution location, spread and shape. The mean of the pairwise distances was calculated within each species, and the four species means were then averaged with equal weights. The strategy difference was VARIABLE minus FIXED. Uncertainty was estimated using 5,000 paired-gene bootstrap replicates (random seed 20261029). Repeated bootstrap draws contributed multiplicity-weighted comparisons between distinct original gene IDs; self-comparisons were excluded. This analysis describes the two combined design strategies, not the isolated causal effect of arm-length flexibility; W_1_ is a distributional distance rather than a between-gene variance component.

#### Sensitivity analyses

For the equal-pair-count sensitivity analysis of within-gene T_m_ dispersion (Supplementary Figure S2), for each gene, the number of retained pairs was N = min(N_fixed_, N_variable_). Two deterministic selections were examined: pairs ordered by descending design score, with candidate ID as the tie-breaker, and pairs ordered by genomic coordinate, with candidate ID as the tie-breaker. The resulting comparisons of predicted T_m_ dispersion were descriptive. No random subsampling, confidence intervals or inferential tests were performed for this sensitivity analysis.

For the between-gene distribution analysis (Supplementary Figure S3), both deterministic equal-pair-count selections (score order and genomic-coordinate order), minimum-pair thresholds of two and five under both strategies, species-by-GC strata, and leave-one-species-out subsets were used for sensitivity checks.

#### Data visualisation

The relationship between whole-CDS GC content and the proportion of GC-compatible 25-nt windows (Figure 1) was visualised using locally weighted scatterplot smoothing (LOWESS) (Cleveland, 1979; frac = 0.30, it = 0), without extrapolation; low-support curve segments were dotted. Whole-CDS GC distributions were shown as violin plots. For T_m_-compatible position densities (Figure 2), positive-value Gaussian kernel density estimates (KDEs) with Scott bandwidth represented the violin distributions, while zeros were displayed separately. Figure 3 also used violin plots, with zero values displayed separately and individual outliers shown. Supplementary Figure S1 grouped absolute pair counts into five mutually exclusive categories. Embedded box plots show the median, interquartile range and 1.5 × IQR whiskers; Figures 1 and 2 omit outliers. Species colours and design-pattern encodings follow the corresponding legends.

**Figure 1.**
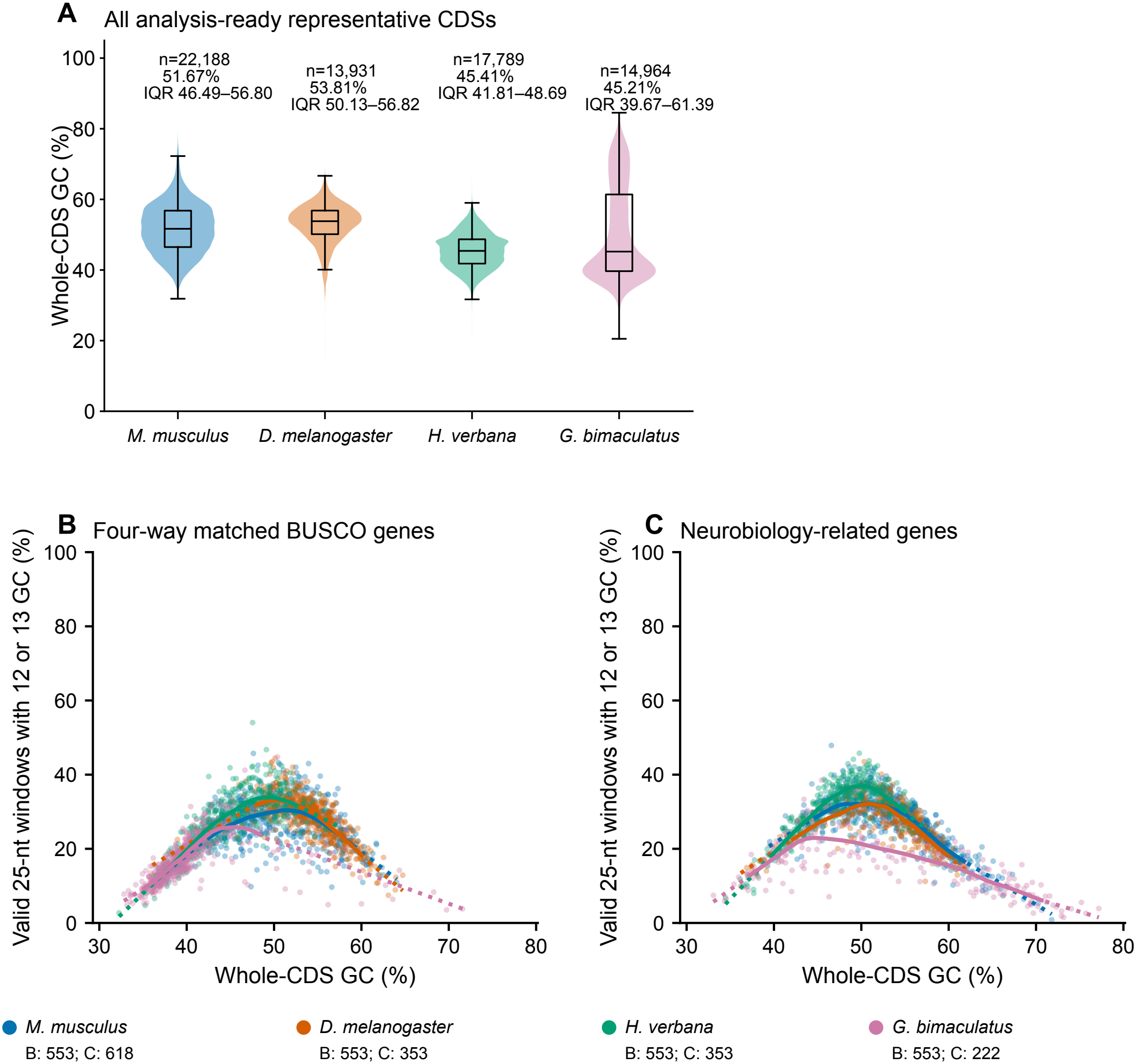
GC composition and local sequence compatibility with fixed-length HCR probe design across four species. (A) Distribution of whole-CDS GC content among representative coding sequences (CDSs) from *Mus musculus* (n = 22,188), *Drosophila melanogaster* (n = 13,931), *Hirudo verbana* (n = 17,789) and *Gryllus bimaculatus* (n = 14,964). Violin plots use Gaussian kernel density estimates (KDEs) with Scott bandwidth and include box plots showing the median, interquartile range (IQR) and 1.5 × IQR whiskers; outliers are not shown. (B) Relationship between whole-CDS GC content and the proportion of 25-nt windows containing 12 or 13 G/C nucleotides in 553 conserved single-copy BUSCO genes shared among the four species. (C) Corresponding relationship in neurobiology-related genes (*M. musculus* n = 618, *D. melanogaster* n = 353, *H. verbana* n = 353 and *G. bimaculatus* n = 222), including genes without one-to-one orthologous relationships. In (B) and (C), each point represents one gene. Curves show species-specific LOWESS fits (frac = 0.30, it = 0); dotted segments indicate regions outside the central 90% of observed GC values or with fewer than 10 genes within ±2.5 GC percentage points. Colours identify species throughout.

**Figure 2.**
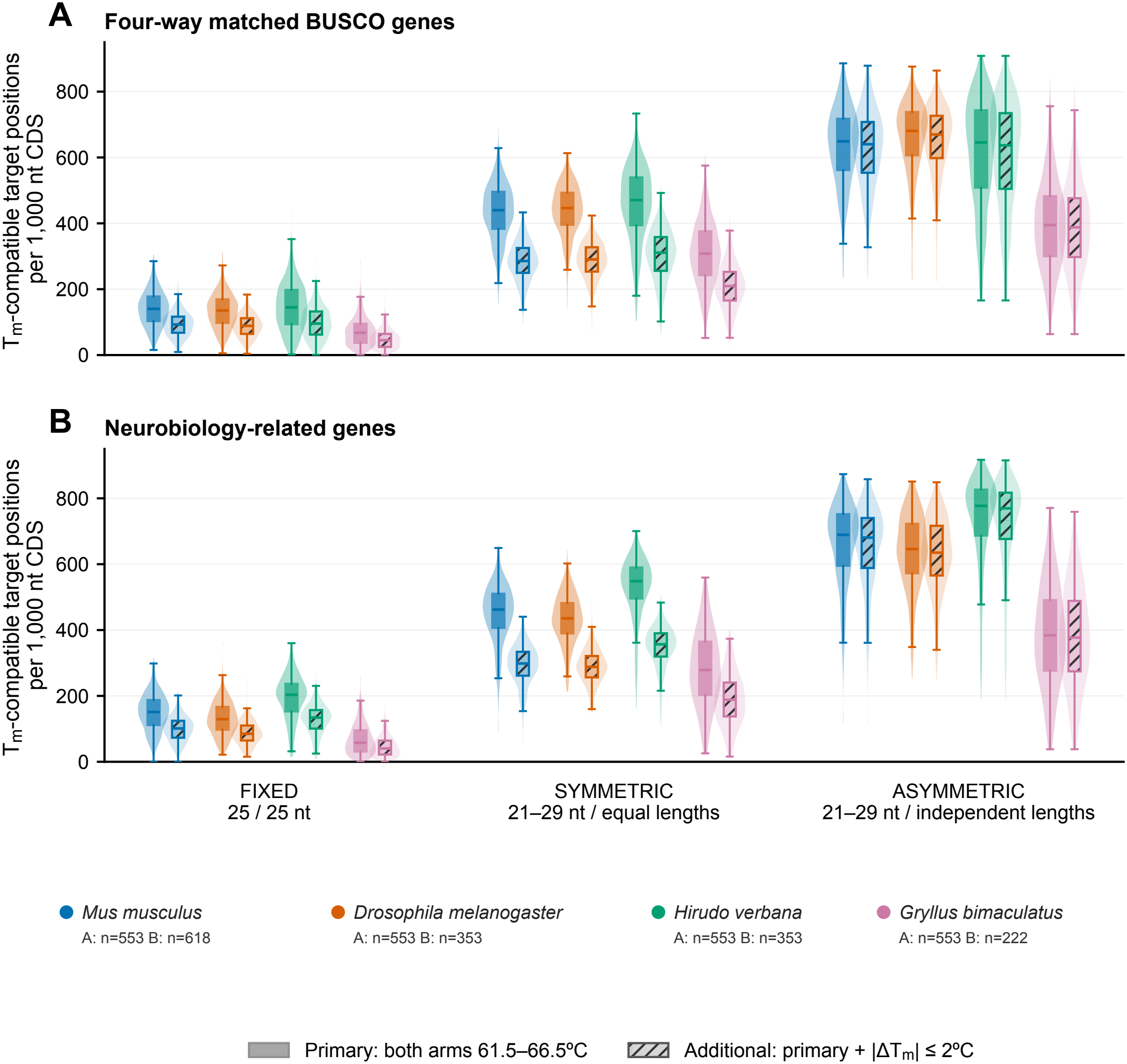
Thermodynamically compatible split-probe target positions under fixed and variable arm lengths. (A) Density of T_m_-compatible target positions in 553 conserved single-copy BUSCO genes shared among four species. (B) Corresponding comparison in neurobiology-related genes (*M. musculus* n = 618, *D. melanogaster* n = 353, *H. verbana* n = 353 and *G. bimaculatus* n = 222). Three designs were compared: FIXED (25/25-nt arms), SYMMETRIC (equal 21–29-nt arms) and ASYMMETRIC (independently variable 21–29-nt arms). The primary criterion required both arms to have Primer3-predicted DNA/DNA T_m_ values of 61.5–66.5°C; the additional criterion also required |ΔT_m_| ≤ 2°C. Qualifying positions were counted once per 2-nt gap and expressed per 1,000 nt CDS, irrespective of the number of qualifying arm-length combinations. These positions represent potentially overlapping candidates rather than selected probe pairs. Violin plots show positive-value Gaussian KDEs with Scott bandwidth, truncated to observed positive support and scaled by the positive fraction, with zero values indicated separately; box plots include all genes and show the median, interquartile range and 1.5 × IQR whiskers; outliers are not shown. Colours identify species, and solid and hatched boxes indicate the primary and additional criteria, respectively.

### Computational environment

Computational probe-design analyses were performed using SPD v2.0.0 on Ubuntu 24.04.5 (x86_64) with Python 3.11, Bowtie2 v2.5.5, BLASTN v2.17.0+, libprimer3 v2.6.1 and RNAfold v2.7.2. Reference-genome FASTA sequences described above were used to build the genomic search indexes and databases.

Data visualisation was performed using Python, including NumPy v1.26.4 and Matplotlib v3.6.3 for Figure 1 and statsmodels v0.14.4 for LOWESS smoothing.

### Whole-mount HCR and tissue clearing

Whole-mount fluorescence *in situ* HCR was performed on segmental ganglia of *H. verbana* using a protocol adapted from the ISHpalette short-hairpin HCR method (Tsuneoka and Funato, 2020; Nepa Gene). Hybridization and amplification buffers were prepared in-house according to the manufacturer’s formulations.

#### Animals

Commercially sourced medicinal leeches (*Hirudo verbana*) were maintained at 4°C and acclimated to approximately 15°C before experiments, following the husbandry procedures described by Tomina et al. (2026). Before dissection, animals were cold-anaesthetised using chilled leech saline.

#### Probe design

For experimental HCR, split-initiator probes targeting HVER_015830 (*TpH* homologue) were designed using an earlier version of SPD (v1.4.0), which supported independent adjustment of target-binding arm lengths, thermodynamic evaluation of individual arms, genomic-specificity screening and dynamic programming-based selection of non-overlapping probe pairs. These core design principles were retained during subsequent development of SPD. The permitted target-binding arm lengths were 21–27 nt, with a GC-content range of 35–65% and a configured T_m_ range of 58–66°C. The predicted T_m_ values of the selected target-binding arms ranged from 58.0 to 62.9°C. The experimental probe pairs incorporated the S41 split-initiator sequences. A set of 14 non-overlapping probe pairs was synthesised by Integrated DNA Technologies (IDT, Coralville, IA, USA). The complete probe sequences are provided in Supplementary Table S3.

#### Tissue preparation and fixation

The leech nervous system was dissected in leech saline following procedures adapted from Tomina and Wagenaar (2018), leaving the connective-tissue sheath intact. Dissected segmental ganglia were pinned onto dental wax to maintain their extended shape and prefixed in 10% formalin in phosphate-buffered saline (PBS; 2.9 mM NaH_2_PO_4_, 9 mM Na_2_HPO_4_ and 135 mM NaCl, pH 7.4) (1:10 dilution of 37% formaldehyde; Sigma-Aldrich, 252549) for 1 h on ice. Specimens were subsequently fixed in 4% paraformaldehyde (PFA) in PBS (prepared from 16% PFA, EM grade; Electron Microscopy Sciences) overnight at 4°C.

After fixation, ganglia were washed three times in PBS containing 0.1% Tween-20 (PBST) and dehydrated sequentially in 50%, 75%, and 100% methanol in PBST for 10 min per step at room temperature.

Specimens were incubated overnight in 100% methanol at −20°C and stored in methanol at −20°C until staining.

#### Permeabilization and hybridization

Specimens were rehydrated through the reverse methanol series for 10 min per step at room temperature and washed in PBST. They were then treated with 10 µg/mL Proteinase K (P8107S; New England Biolabs, MA, USA) in PBST for 10 min at room temperature, washed in PBST, and postfixed in 4% PFA in PBS for 30 min at room temperature. Following three washes in PBST, specimens were transferred to prehybridization buffer.

Prehybridization and hybridization were performed in hybridization buffer containing 1× saline–sodium citrate (SSC) (from 20× stock; Life Technologies, 15557-044), 10% (w/v) dextran sulfate (molecular weight >500,000; Sigma-Aldrich, D6001), 0.1% Tween-20 (from 50% stock; Life Technologies, 00-3005), 50 µg/mL heparin (Sigma-Aldrich, H3393), and 1× Denhardt’s solution (from 50× stock; Life Technologies, 750018). Prehybridization lasted at least 30 min, followed by overnight hybridization with target-specific split-initiator probes (20 nM each). Both steps were performed in 2-mL round-bottom tubes containing 50 or 100 µL of solution in a thermoshaker at 37°C and 200 rpm. After hybridization, specimens were washed three times in 1 mL of 0.5× SSC containing 0.1% Tween-20 for 30 min per wash at 37°C and 500 rpm. For the P2-omission control, the P2 probe pool was omitted while the P1 probe concentration and all other staining conditions were maintained.

#### HCR amplification

Pre-amplification and amplification were performed using an amplification buffer containing 8× SSC, 100 mM MgCl_2_, 10% (w/v) dextran sulfate and 0.2% Triton X-100. Before amplification, specimens were pre-incubated in amplification buffer without hairpins at 25°C and 200 rpm. ATTO 550-labelled S41 hairpins (ISHpalette Short hairpin amplifier, ATTO550-S41, IPL-R-S41; Nepa Gene) were used for HCR amplification. Hairpins H1 and H2 were heat-denatured and cooled according to the manufacturer’s instructions. For each amplification reaction, 2 µL each of hairpins H1 and H2 were added per 100 µL of amplification buffer (1 µL each per 50 µL). Amplification was performed for 2 h at 25°C and 200 rpm. Specimens were subsequently washed three times in 1 mL PBST for 15 min each.

#### Optical clearing

Specimens were transferred to an iohexol-based solution (iohexol, isomer mixture; Tokyo Chemical Industry, I0903) containing 27.5% (w/v) iohexol overnight, followed by a solution containing 55% (w/v) iohexol for 3 h. Both solutions contained 2× SSC, 1.5 mM EDTA (pH 8.0), 0.1% Triton X-100, and 0.05% Tween-20. Clearing was performed at 25°C and 200 rpm in the dark. Specimens were subsequently stored in 55% iohexol clearing solution at 4°C. The clearing solution was replaced with SeeDB2G solution (SeeDB2 Trial Kit, 294-80701; FUJIFILM Wako, Osaka, Japan; Ke and Imai, 2018), and specimens were kept at 4°C for at least one day before imaging.

### Confocal microscopy and image processing

#### Confocal image acquisition

Images were acquired at the Nikon Imaging Center, Research Institute for Electronic Science, Hokkaido University, using a Nikon A1 confocal microscope equipped with an Apo LWD 25×/1.10 NA water-immersion objective and NIS-Elements AR (v5.01.00). Images were recorded at 512 × 512 pixels with an xy sampling of 0.99437 µm/pixel. The SG7 P1+P2 stack comprised 308 optical sections with z-steps of approximately 1.025 µm; the SG10 P1-only stack comprised 280 sections with z-steps of 0.900 µm. Signals were acquired with 488-nm and 561-nm excitation. The 561-nm laser setting was 16 for P1+P2 and 36 for P1 only; the corresponding detector HV settings were 100 and 108, and pinhole diameters were 66.41 and 56.19 µm, respectively.

#### Image processing and visualisation

Confocal images were processed using Fiji 2.16.0 (ImageJ 1.54p) with the Bio-Formats plugin. Maximum-intensity projections and selected optical sections were used to visualise the spatial distribution of HCR signals. ATTO 550 fluorescence and tissue autofluorescence were pseudocoloured in magenta and green, respectively. Image contrast was adjusted using linear intensity scaling. For maximum-intensity projections, the display range of the autofluorescence channel was set to 0–3000 for both preparations, whereas that of the ATTO 550 channel was set to 0–300 for the P1+P2 preparation and 0–2000 for the P2-omission control. Images were evaluated qualitatively to assess the spatial distribution of neuronal labelling.

### Declaration of generative AI use

Generative AI tools, including ChatGPT, OpenAI Codex, and Claude Code, were used to assist with software development, code generation and debugging, bioinformatics and statistical analysis workflows, and data visualisation. AI-generated code and computational outputs were reviewed and validated by the authors through source-code inspection, automated testing, and independent verification of numerical results, as applicable. The authors specified the scientific algorithms, analysis parameters and acceptance criteria, and retained responsibility for all scientific decisions, interpretation of results, and the accuracy and integrity of the work.

## Results

### GC composition and local probe-design compatibility across species

To assess the availability of target regions meeting conventional fixed-length HCR probe-design criteria across different species and genes, we first compared GC-content distributions of coding sequences (CDSs) from four species. We then examined the proportion of local 25-nt regions satisfying the recommended GC-content range of 45–55%.

We analysed whole-CDS GC content in 68,872 representative coding sequences obtained from reference gene annotations for four species: 22,188 from mouse, 13,931 from *Drosophila*, 17,789 from *Hirudo*, and 14,964 from *Gryllus*. Median whole-CDS GC content was 51.67%, 53.81%, 45.41%, and 45.21%, respectively (Figure 1A). The *Gryllus* distribution was particularly broad (interquartile range, 39.67– 61.39%).

To examine whether whole-CDS composition was reflected in the availability of local regions meeting the conventional 25-nt GC criterion, we analysed two gene sets: conserved single-copy orthologues shared by all four species and neurobiology-related genes (Supplementary Tables S1 and S2, respectively). For 553 matched BUSCO genes per species, median proportions of 25-nt windows meeting the GC criterion were 27.42%, 29.16%, 26.98%, and 16.72%, respectively (Figure 1B). In the neurobiology-related sets (618, 353, 353, and 222 genes), corresponding medians were 28.54%, 27.05%, 32.91%, and 15.10% (Figure 1C). Local-window compatibility varied across genes and species, with *Gryllus* showing the lowest median in both panels. Whole-CDS GC content alone did not uniquely determine the proportion of qualifying local windows.

### Independent arm-length adjustment expands T_m_-compatible target sites

To compare fixed- and variable-length binding regions using a common thermodynamic criterion, we first determined a reference T_m_ interval from 25-nt windows satisfying the conventional 45–55% GC criterion. We analysed 26,621,494 qualifying windows across the four species. The weighted Primer3 T_m_ distribution had a median of 64.08°C, with the 5th and 95th percentiles at 61.66°C and 66.53°C, respectively. Based on these values, we selected a reference interval of 61.5–66.5°C, encompassing 90.88% of the weighted distribution.

Using this reference T_m_ range, we evaluated 6,492,477 potential probe-pair binding positions across 3,744 CDSs. We compared three designs: two fixed 25-nt binding regions, two equally long regions varying from 21 to 29 nt, and two regions whose lengths varied independently from 21 to 29 nt.

The 6,492,477 positions represent unique, physically placeable 2-nt gap loci before T_m_ filtering, rather than distinct arm-length combinations. Genes with no T_m_-compatible positions were retained with zero counts.

In both the conserved single-copy and neurobiology-related gene sets, variable-length designs increased the number of target positions where both binding regions satisfied the reference T_m_ criterion (Figure 2A, B). Allowing the two regions to vary together increased the number of qualifying positions, and adjusting their lengths independently increased it further. Across the eight species-by-gene-set groups, the median increase relative to fixed-length design ranged from 320 to 561 qualifying positions per 1,000 nt of CDS, calculated from the differences within individual genes.

The advantage of independent length adjustment was especially apparent when the two binding regions were additionally required to have predicted T_m_ values within 2°C of each other. This stricter criterion reduced qualifying positions by approximately one-third for fixed-length and symmetric variable-length designs. By contrast, asymmetric variable-length design retained approximately 99% of the positions that qualified without this additional requirement (Figure 2A, B).

### Development of Split Probe Designer for variable-length HCR probe design

To translate the design principle established above into a practical workflow, we developed Split Probe Designer (SPD), a Python application that systematically explores independently variable target-binding arm lengths. SPD integrates sequence, thermodynamic, genomic-specificity and secondary-structure screening with score-based non-overlapping probe-pair selection, and outputs complete P1/P2 oligonucleotide sequences through graphical and command-line interfaces.

We compared SPD with four publicly available HCR probe-design tools based on their published or publicly available source implementations (Table 1). Although all five tools support split-initiator probe design, they differ in how candidate probes are generated, evaluated and selected. Unlike the four existing tools examined, SPD systematically explores all permitted combinations of independently variable left- and right-arm lengths. SPD also uses weighted interval scheduling to select non-overlapping probe pairs that maximise the total candidate score. In addition, it supports secondary-structure evaluation of complete P1/P2 oligonucleotides and iterative reselection after unsuitable pairs are excluded.

### Variable-length design increases the number of selected non-overlapping probe pairs

We next examined whether the increase in T_m_-compatible target positions translated into a higher yield of non-overlapping probe pairs after the complete SPD screening and selection workflow (Figure 3). Across 478 GC-stratified neurobiology-related genes, the fixed 25-nt design (FIXED25) yielded 8,873 selected probe pairs, compared with 13,107 for independently variable 23–27-nt arms (VAR23–27) and 15,114 for independently variable 21–29-nt arms (VAR21–29), representing increases of 47.7% and 70.3%, respectively. Median probe-pair densities were 7.734, 12.265, and 14.241 pairs/kb CDS, respectively (Figure 3). Among the selected pairs, 65.2% had unequal left- and right-arm lengths under VAR23–27, increasing to 81.9% under VAR21–29.

**Figure 3.**
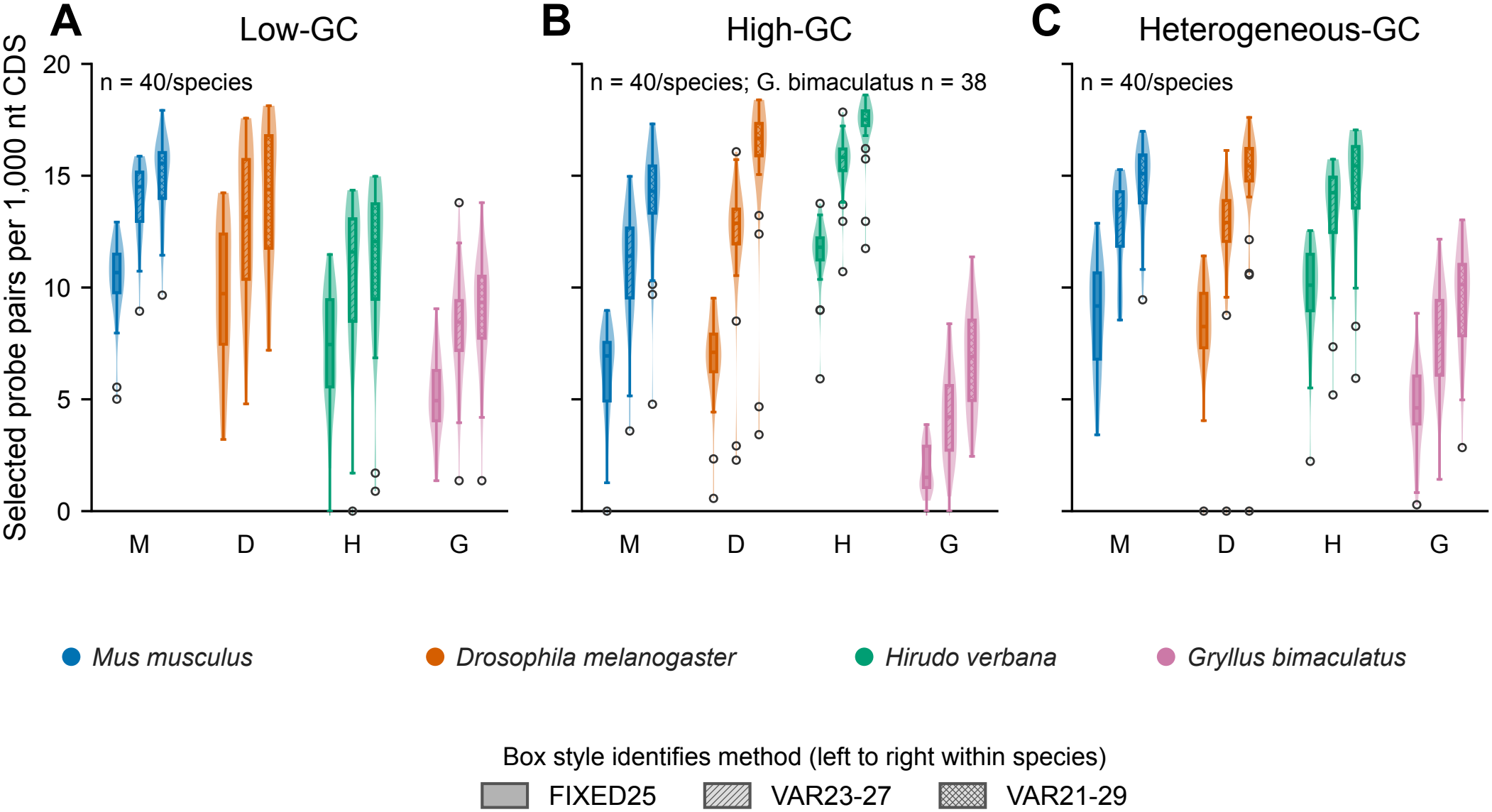
Final selected probe-pair density across GC categories. Density of selected non-overlapping HCR probe pairs in 478 GC-stratified neurobiology-related genes from four species. (A) Low-GC genes. (B) High-GC genes. (C) Heterogeneous-GC genes. Each species contributed 40 genes per category, except *G. bimaculatus* in the High-GC category (n = 38). Three designs were compared: FIXED25 (25/25-nt arms), VAR23–27 (independently variable 23–27-nt arms) and VAR21–29 (independently variable 21–29-nt arms). Probe-pair density was expressed as the number of selected pairs per 1,000 nt CDS. Violin plots show positive-value distributions, with zero values indicated separately; box plots include all genes and show the median, interquartile range, 1.5 × IQR whiskers and individual outliers. Colours identify species (*M. musculus*, *D. melanogaster*, *H. verbana* and *G. bimaculatus*), and box patterns distinguish FIXED25 (solid), VAR23–27 (diagonal hatch) and VAR21–29 (crosshatch).

The increase in probe-pair density was consistent across the selected genes. Of the 478 genes, 471 showed an increase and seven showed no change under VAR23–27 compared with FIXED25; the corresponding numbers were 474 and four under VAR21–29. The additional comparison of VAR21–29 with VAR23–27 showed increases in 435 genes and no change in 43 genes, with no decreases in any comparison.

Across all 478 matched genes, probe-pair density differed among the three designs (Friedman χ2(2) = 928.049, p = 2.998 × 10-202; Kendall’s W = 0.9708). Median within-gene increases were 3.665 pairs/kb for VAR23–27 versus FIXED25 (95% CI 3.557–3.831; Holm-adjusted p = 1.377 × 10-78), 5.215 pairs/kb for VAR21–29 versus FIXED25 (95% CI 5.055–5.388; adjusted p = 6.683 × 10-79), and 1.490 pairs/kb for VAR21–29 versus VAR23–27 (95% CI 1.385–1.565; adjusted p = 5.223 × 10-73). Median densities also increased with wider arm-length ranges in all 12 species-by-GC-category groups (Figure 3).

To assess how the greater final yield translated into probe-set sizes, we grouped the same 478 genes by their absolute numbers of selected pairs (Supplementary Figure S1). The distribution shifted toward larger sets as the permitted arm-length range expanded: ≥20 pairs were obtained for 163 genes (34.1%) with fixed 25-nt arms, 270 (56.5%) with independently variable 23–27-nt arms and 317 (66.3%) with independently variable 21–29-nt arms.

### Comparison with a conventional GC-guided fixed-length design

The comparisons above held the T_m_ acceptance interval constant to evaluate arm-length flexibility. We next asked a different question: whether a variable-length, T_m_-constrained strategy could provide both more probe pairs and more consistent predicted arm T_m_ than a conventional fixed-length, GC-guided strategy approximated within SPD (Supplementary Figure S2). To prioritise the 45–55% GC criterion in the fixed-length strategy, we used 25-nt arms and widened the allowable T_m_ interval to 55–70°C; the variable-length strategy used independently variable 21–29-nt arms, 40–65% GC and T_m_ 61.5–66.5°C. Both were processed by the same SPD screening and selection procedure. Across 478 genes, the fixed- and variable-length strategies selected 7,112 and 15,114 pairs, respectively (medians 11 and 25 per gene). The median paired increase was 14 pairs (95% stratified bootstrap CI 13–14; Holm-adjusted Wilcoxon p = 6.21 × 10^-79^), with higher yield under variable-length design for 474 genes and ties for four.

The variable-length strategy also yielded more uniform predicted arm T_m_ values. Among genes with defined measurements under each strategy, the median within-gene standard deviation (SD) of binding-arm T_m_ was lower for the variable-length strategy (0.658°C; n = 477) than for the GC-guided fixed-length strategy (1.302°C; n = 465). Paired comparison of the 465 genes with valid measurements under both strategies confirmed this reduction (median paired difference, −0.651°C; 95% CI, −0.675 to −0.627°C; Holm-adjusted p = 8.24 × 10^-74^). The T_m_ difference between the two arms of each probe pair was also smaller under the variable-length strategy (median paired difference in gene-level mean |ΔT_m_|, −0.767°C; 95% CI, −0.799 to −0.736°C; Holm-adjusted p = 8.24 × 10^-74^). The lower T_m_ variability was also observed when the number of selected probe pairs was matched between strategies. Because the two strategies differed in arm length, GC-content range and T_m_ acceptance criteria, these results reflect their combined effects rather than the effect of arm-length variation alone.

### Between-gene similarity of predicted arm-T_m_ distributions

To compare predicted arm-T_m_ distributions across target genes, we calculated between-gene 1-Wasserstein (W_1_) distances for the two design strategies (Supplementary Figure S3). Among the 465 genes with at least one selected pair under both strategies, the equal-species mean between-gene 1-Wasserstein (W_1_) distance was 0.653°C for the GC-guided fixed-length strategy and 0.277°C for the variable-length strategy (variable minus fixed, −0.376°C; 95% stratified paired-gene bootstrap CI, −0.407 to −0.347°C). The VARIABLE/FIXED ratio was 0.424 (95% CI, 0.403–0.447). The reduction was observed in all four species and was retained across the sensitivity analyses, including comparisons with matched numbers of selected probe pairs.

### Variable-length probe design expands probe placement along individual target sequences

To illustrate how variable-length design affects the number and distribution of selected probe pairs along individual genes, we compared probe placement under fixed- and variable-length conditions using four genes related to serotonin biosynthesis in *Hirudo* and *Gryllus* (Figure 4). These included TrH- and TpH-related genes, whose homologues have previously been characterised in *G. bimaculatus* (Watanabe et al., 2011). For the *Hirudo* genes HVER_003232 and HVER_015830, the number of selected non-overlapping probe pairs increased from 13 to 18 and from 19 to 23, respectively, when independently variable 21–29-nt binding arms were used instead of fixed 25-nt arms. Similarly, for the *Gryllus* genes Gbim.chr9G0003000 and Gbim.chrXG0012800, the corresponding numbers increased from 5 to 18 and from 15 to 19, respectively. Across the four genes, variable-length design increased the total number of selected probe pairs from 52 to 78, while altering their distribution along the coding sequences.

**Figure 4.**
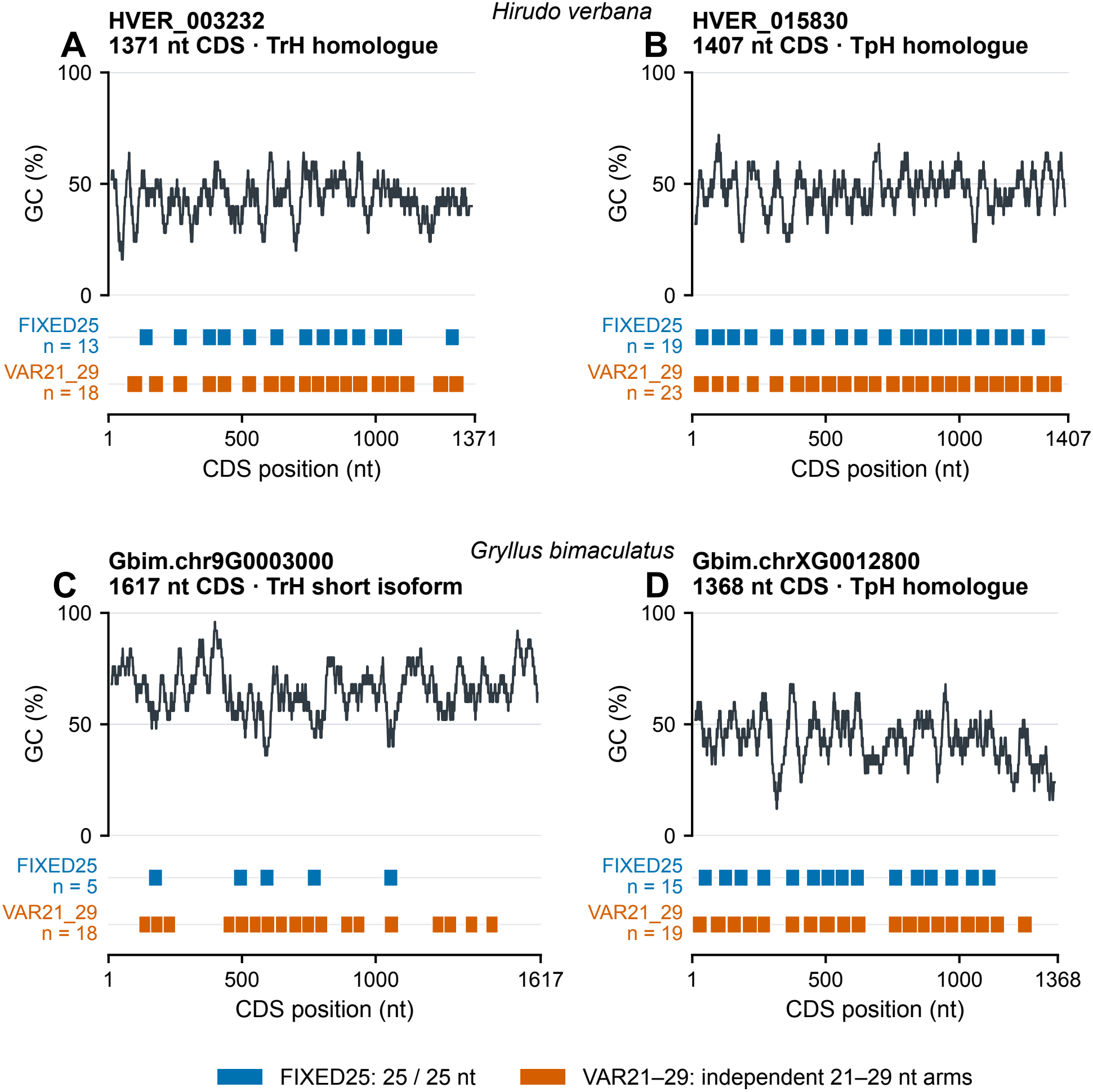
Distribution of selected HCR probe pairs along *TrH*- and *TpH*-related coding sequences in leech and cricket. Positions of selected non-overlapping HCR probe pairs along coding sequences (CDSs) of *TrH* and *TpH* homologues in *H. verbana* and *G. bimaculatus*. (A) *H. verbana TrH* homologue HVER_003232 (1,371 nt). (B) *H. verbana TpH* homologue HVER_015830 (1,407 nt). (C) *G. bimaculatus TrH* short isoform Gbim.chr9G0003000 (1,617 nt; corresponding to GenBank AB618095.1). (D) *G. bimaculatus TpH* homologue Gbim.chrXG0012800 (1,368 nt; identical to GenBank AB618096.1). Upper traces show local GC content calculated using 25-nt sliding windows at 1-nt intervals, plotted at window centres without additional smoothing. Lower tracks indicate selected probe pairs under FIXED25 (25/25-nt arms, blue) and VAR21–29 (independently variable 21–29-nt arms, vermilion). Each tile spans both target-binding arms and the intervening 2-nt gap, displayed as a continuous region. Coordinates are one-based and inclusive; panel widths are proportional to CDS length on a common nucleotide scale.

### Experimental application of SPD-designed probes to whole-mount HCR

To examine the experimental applicability of variable-length probe design, we performed whole-mount HCR targeting a *TpH* homologue in segmental ganglia of *H. verbana*. The experimental probe set comprised 14 non-overlapping probe pairs designed using an earlier version of SPD under different design conditions from those used in the computational comparison shown in Figure 4. The target-binding arms ranged from 21 to 27 nt in length, and 13 of the 14 pairs had unequal arm lengths. None of the pairs consisted of two 25-nt arms. Of the 28 target-binding arms, 20 (71.4%) were shorter than the conventional length of 25 nt. The probe sequences are provided in Supplementary Table S3.

In the sheath-intact preparation (segmental ganglion 7; SG7) hybridized with both P1 and P2 probe pools, discrete fluorescence was observed in neuronal somata (Figure 5A). Selected optical sections revealed seven labelled somata (Figure 5C–G), whose positions were consistent with three bilateral pairs of previously characterised serotonin-containing neurons (Retzius cells, cells 21 and cells 61) and a putative unpaired posteromedial serotonin-containing (PMS) neuron. The latter assignment is consistent with the reported occurrence of PMS neurons in SG3–SG7 of *Hirudo medicinalis* (Nusbaum and Kristan, 1986; Macagno and Stewart, 1987).

**Figure 5.**
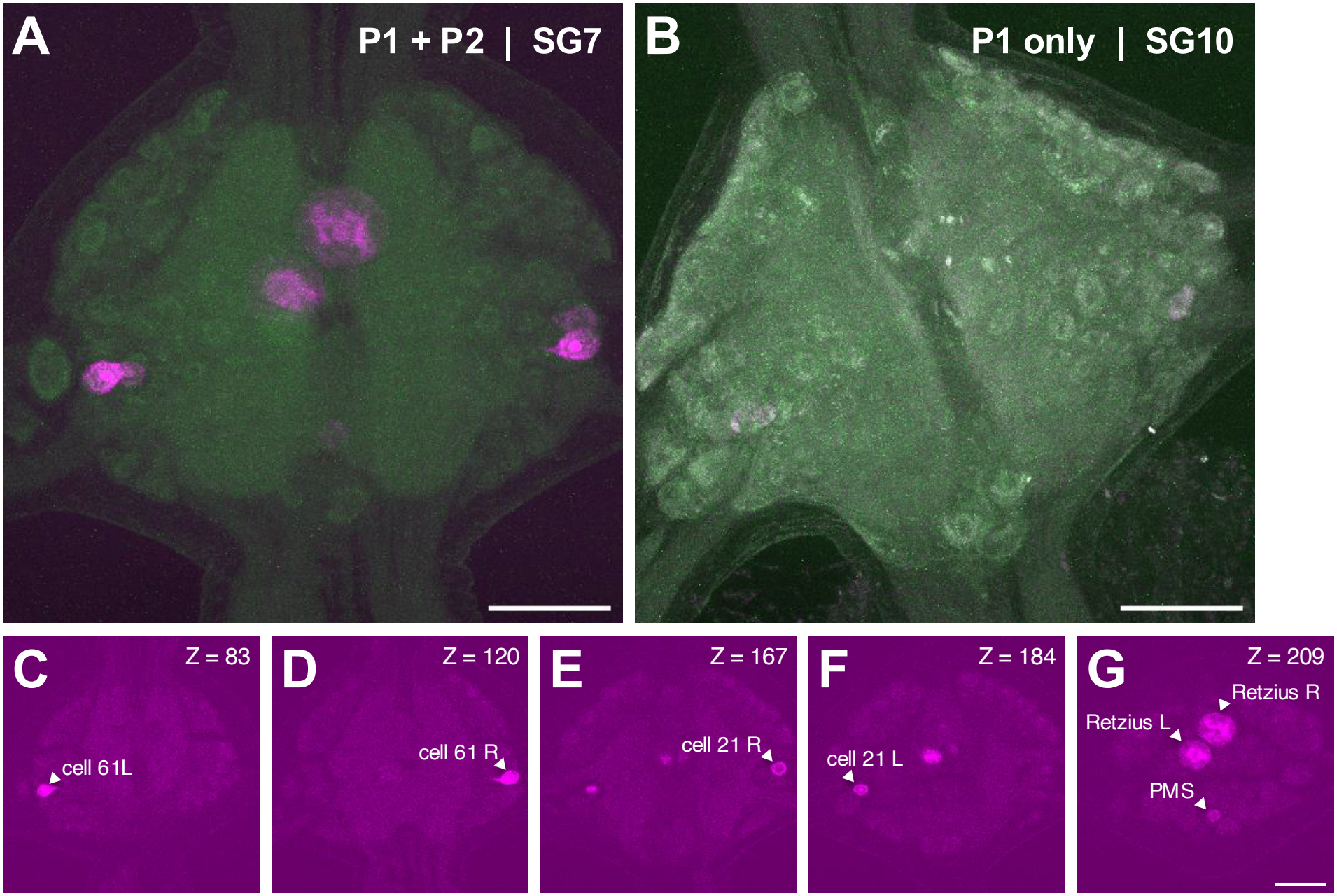
Whole-mount fluorescent *in situ* HCR targeting *TpH* homologue in the segmental ganglia of *Hirudo verbana*. (A) Maximum-intensity projection of confocal images of SG7 stained with both P1 and P2 probe pools. (B) Maximum-intensity projection of SG10 processed with the P1 probe pool alone (P2-omission control). The 561-nm-excited ATTO 550 detection channel is shown in magenta, and 488-nm-excited tissue autofluorescence in green. (C–G) Individual optical sections from the SG7 P1+P2 stack shown in A (z-slices 83, 120, 167, 184 and 209, respectively), arranged in ascending z order. Arrows indicate seven labelled somata whose positions are consistent with three bilateral pairs (Retzius neurons, cells 21 and cells 61) and one unpaired posteromedial neuron (putative PMS; Nusbaum and Kristan, 1986; Macagno and Stewart, 1987). Display ranges were 0–300 for magenta in A, 0–2000 for magenta in B, and 0–3000 for green in both panels. Scale bars, 100 µm (A,B). The P1-only preparation was imaged using a higher 561-nm laser setting (36 versus 16) and detector HV setting (108 versus 100).

A separate SG10 preparation receiving P1 alone was examined as a P2-omission control (Figure 5B). The P2-omission control showed no distinct neuronal labelling comparable to that observed in the preparation hybridized with both P1 and P2 probes.

## Discussion

We developed Split Probe Designer (SPD) to expand the design space of split-initiator HCR v3 probes. Independent adjustment of adjacent target-binding arm lengths increased both the number of positions meeting a common T_m_ criterion and the yield of selected non-overlapping probe pairs after the complete screening workflow. In a separate comparison, the T_m_-constrained variable-length strategy combined higher probe-pair yields with smaller predicted between-arm T_m_ differences, reduced within-gene T_m_ dispersion and greater similarity of arm-T_m_ distributions across genes.

The principal distinction between SPD and the existing tools examined (Table 1) is the systematic exploration of independently variable left- and right-arm lengths. Rather than restricting the search to a predetermined arm length, SPD uses thermodynamic criteria to evaluate alternative arm-length combinations at each target position. Score-sum weighted interval scheduling and secondary-structure evaluation with reselection integrate this expanded design space into a practical workflow for selecting complete probe sets.

The value of flexible probe design arises from variation in nucleotide composition among species, transcripts and local target regions. Genomic GC content differs substantially among animal lineages, with AT-rich genomes reported in the cnidarian *Hydra magnipapillata* (Chapman et al., 2010) and the honeybee *Apis mellifera* (Honeybee Genome Sequencing Consortium, 2006). However, genome-wide GC content does not directly determine the nucleotide composition of individual transcripts, and substantial variation also occurs among genes and along individual coding sequences. In our analysis of four species, whole-CDS GC distributions differed markedly, and the proportion of local 25-nt windows satisfying conventional GC-content criteria varied considerably among genes, even among those with similar overall CDS GC contents (Figure 1). These observations indicate that fixed-length probe designs relying on uniform sequence-composition criteria may impose different constraints on different target transcripts. Adjusting arm lengths to local sequence composition while maintaining a common T_m_ range therefore provides a way to accommodate this variation. This flexibility may be particularly useful for short transcripts and sequences with heterogeneous GC content, for which the number of suitable binding regions is limited.

Compared with the conventional GC-guided fixed-length strategy, the T_m_-constrained variable-length strategy increased probe-pair yield and improved predicted thermodynamic uniformity at three levels. Within an HCR v3 probe pair, P1 and P2 must bind adjacent target regions to assemble the complete amplification initiator. The smaller between-arm T_m_ differences observed under the variable-length strategy may reduce imbalances in binding stability that could limit simultaneous occupancy. Within each gene, reduced dispersion of arm T_m_ across selected pairs may lessen differences in binding behaviour among probes in the same set. Across genes, the distributions of arm T_m_ were more similar among probe sets designed for different targets (Supplementary Figure S3). This consistency may reduce variation in probe hybridization behaviour among target genes with diverse sequence compositions under standardised hybridization conditions.

The application of SPD-designed probes to whole-mount fluorescent *in situ* HCR in *Hirudo verbana* demonstrates the experimental feasibility of using variable-length and asymmetric target-binding arms. Despite containing no conventional 25/25-nt probe pairs, the probe set produced spatially localised fluorescence in sheath-intact ganglia, with a labelling pattern consistent with the known distribution of serotonin-containing neurons. These observations demonstrate that fixed-length target-binding arms are not a prerequisite for successful split-initiator HCR. Notably, more than 70% of the target-binding arms in the experimentally tested probe set were shorter than the conventional 25-nt length. This illustrates that flexible probe design can accommodate local sequence composition not only by extending but also by shortening target-binding arms. For a given number of probe pairs, shorter total oligonucleotide lengths may reduce synthesis costs when pricing depends on sequence length. Such spatial gene-expression analyses may help link established identified-neuron physiology with molecular characterisation in the medicinal leech (Tomina and Watanabe, 2026).

In conclusion, shifting the primary design criterion from fixed arm length to defined thermodynamic properties provides a flexible framework for split-initiator HCR probe design. Independent arm-length adjustment expands the design space, and the T_m_-constrained variable-length strategy combines increased probe-pair yield with more uniform predicted T_m_. The successful application of variable-length probes to whole-mount HCR illustrates the practical potential of SPD for spatial gene-expression analysis in diverse nervous systems and other biological tissues.

## Acknowledgements

We thank the Nikon Imaging Center at Hokkaido University for providing access to confocal microscopy facilities and imaging equipment.

## Author contributions

T.W. and Y.T. conceived the study. T.W. developed Split Probe Designer and performed the computational and bioinformatics analyses. Both authors conducted the HCR experiments, and Y.T. performed fluorescence imaging. T.W. wrote the original manuscript, and Y.T. reviewed and edited it. Both authors contributed equally to this work.

## Data and resource availability

Split Probe Designer (SPD) is available from the project’s GitHub repository (https://github.com/cricket-neuroethology-lab/split-probe-designer). Version 2.0.0, used for the comparative computational analyses, and version 1.4.0, used to design the experimental HCR probes, are available as archived releases. The comparative computational probe-design analyses were performed using SPD v2.0.0. The conserved single-copy ortholog dataset and neurobiology-related gene dataset, including GC characteristics and comparative probe-design results, are provided in Supplementary Tables S1 and S2, respectively. The complete sequences of the 14 experimentally used HCR probe pairs (28 oligonucleotides) are provided in Supplementary Table S3. The reference genome and annotation versions used in the analyses are specified in Materials and Methods.

## Supplementary materials

**Supplementary Figure S1.** Distribution of final selected probe-pair counts under fixed- and variable-length designs.

**Supplementary Figure S2.** Comparison of probe-pair yield and arm-T_m_ uniformity between conventional GC-guided fixed-length and T_m_-constrained variable-length designs.

**Supplementary Figure S3.** Between-gene similarity of arm-T_m_ distributions under GC-guided fixed-length and T_m_-constrained variable-length designs.

**Supplementary Table S1.** Conserved single-copy BUSCO orthologues across four species (553 markers; 2,212 CDSs).

**Supplementary Table S2.** Neurobiology-related genes across four species (98 functional groups; 1,546 genes), including GC characteristics and comparative probe-design results for 478 genes.

**Supplementary Table S3.** Complete sequences of HCR probe pairs used for whole-mount detection of TpH homologue transcripts in *Hirudo verbana* (14 probe pairs; 28 oligonucleotides).

**Supplementary Table S4.** Configurable parameters and fixed computational settings of SPD v2.0.0.

