## Supplementary Information for "Variable-length split-initiator HCR probe design for spatial gene-expression analysis in nervous systems"

### Supplementary inform

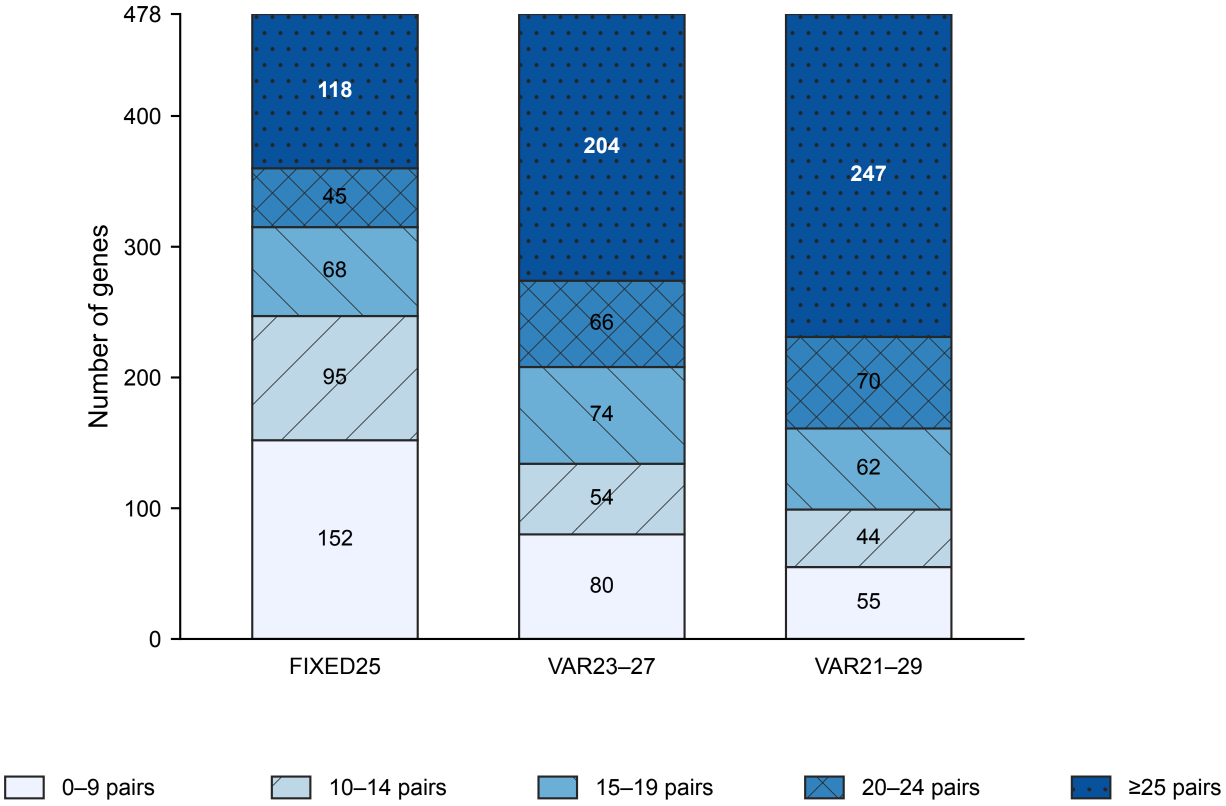


**Supplementary Figure S1.** Distribution of genes by the number of selected HCR probe pairs.

Stacked bars show the numbers of genes falling into five mutually exclusive categories of final selected non-overlapping probe pairs (0–9, 10–14, 15–19, 20–24 and ≥25 pairs). The same 478 genes and three design configurations (FIXED25, VAR23–27 and VAR21–29) as in Figure 3 were used; unlike the CDS-length-normalised densities in Figure 3, this figure shows absolute pair-count categories per gene. Each bar totals 478 genes. Blue shades progress from light to dark with increasing pair count, and hatching provides an additional distinction. These categories describe probe-set sizes rather than experimentally established thresholds for HCR detection.

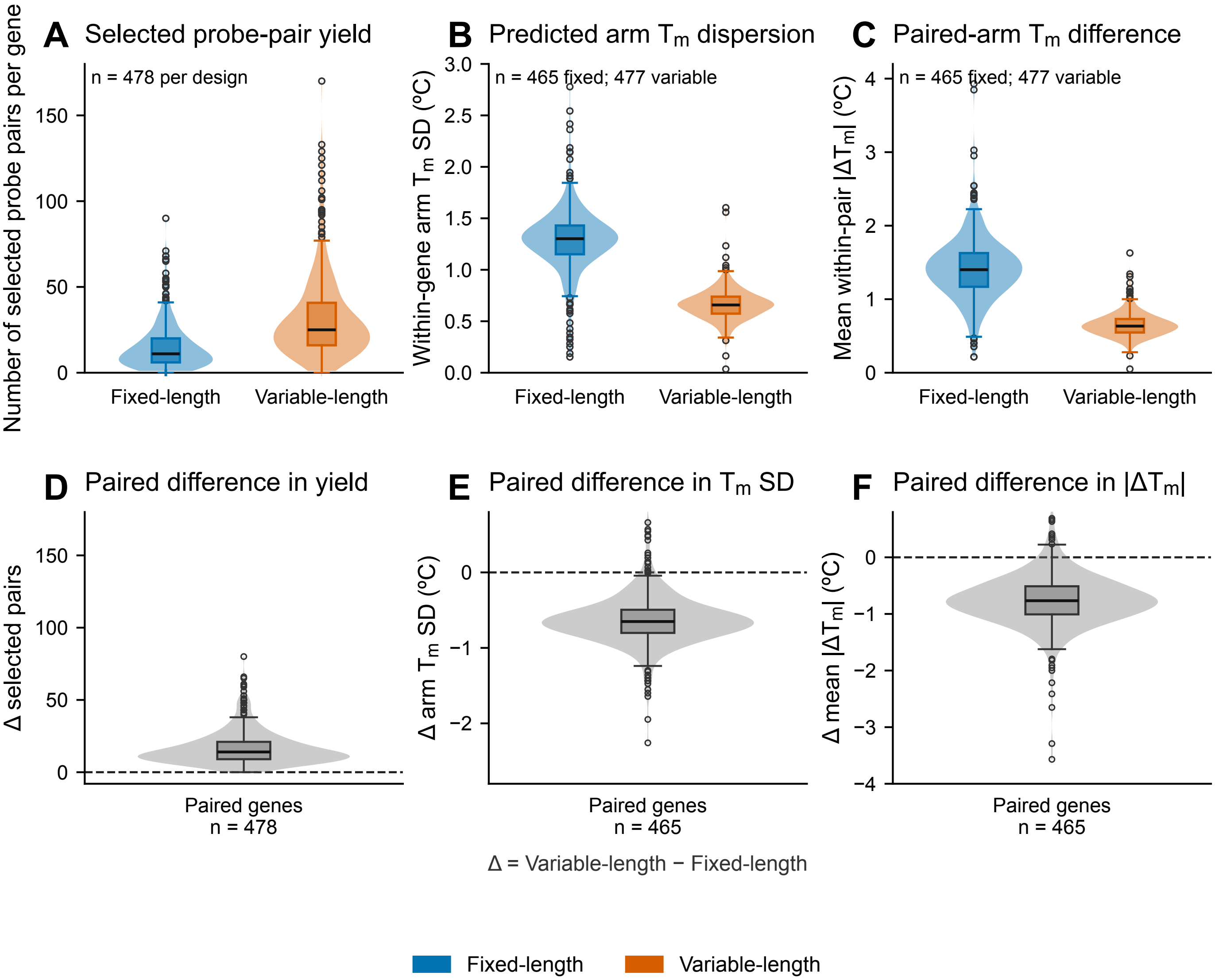



**Supplementary Figure S2.** Final probe-pair yield, predicted $T_m$ dispersion, and paired gene-level differences under fixed- and variable-length design strategies.

(A–C) Distributions of (A) final selected non-overlapping probe pairs per gene, (B) within-gene SD of predicted arm $T_m$ and (C) gene-level mean absolute $T_m$ difference between the two arms of each probe pair. (D–F) Corresponding distributions of gene-level paired differences, defined as variable-length minus fixed-length; dashed horizontal lines indicate zero. The fixed-length strategy approximated conventional 25-nt, GC-guided probe design within SPD (45–55% GC), with the $T_m$ acceptance range widened to 55–70ºC to avoid excessive exclusion of GC-compatible candidates. The variable-length strategy independently varied both arms from 21 to 29 nt (40–65% GC; $T_m$ 61.5–66.5ºC). Both strategies used a preferred $T_m$ of 64ºC and otherwise matched screening and selection settings, without a pair-count cap. Blue indicates fixed-length and vermilion variable-length. Coloured violins show positive-value Gaussian KDEs (Scott bandwidth), with zero-pair observations indicated separately; grey distributions show paired differences in D–F; embedded boxes show medians, interquartile ranges and 1.5 × IQR whiskers, with individual outliers. Panels A and D include all 478 genes. Panels B and C show genes with defined $T_m$ measurements under each strategy (465 for fixed-length and 477 for variable-length design). Paired comparisons in panels E and F were restricted to the 465 genes with defined measurements under both strategies. Missing measurements were not assigned zero. Median paired differences (95% species-by-GC-stratified bootstrap CIs; 20,000 replicates) were +14 pairs [+13, +14], −0.651ºC [−0.675, −0.627] and −0.767ºC [−0.799, −0.736] for D–F, respectively. Holm-adjusted two-sided paired Wilcoxon p-values were $6.21 \times 10^{-79}$, $8.24 \times 10^{-74}$ and $8.24 \times 10^{-74}$, respectively. The comparison evaluates the combined effects of arm length, GC-content range and $T_m$ acceptance range, rather than arm-length variation alone. $T_m$ values are DNA/DNA predictions, not experimentally measured RNA binding or fluorescence uniformity.

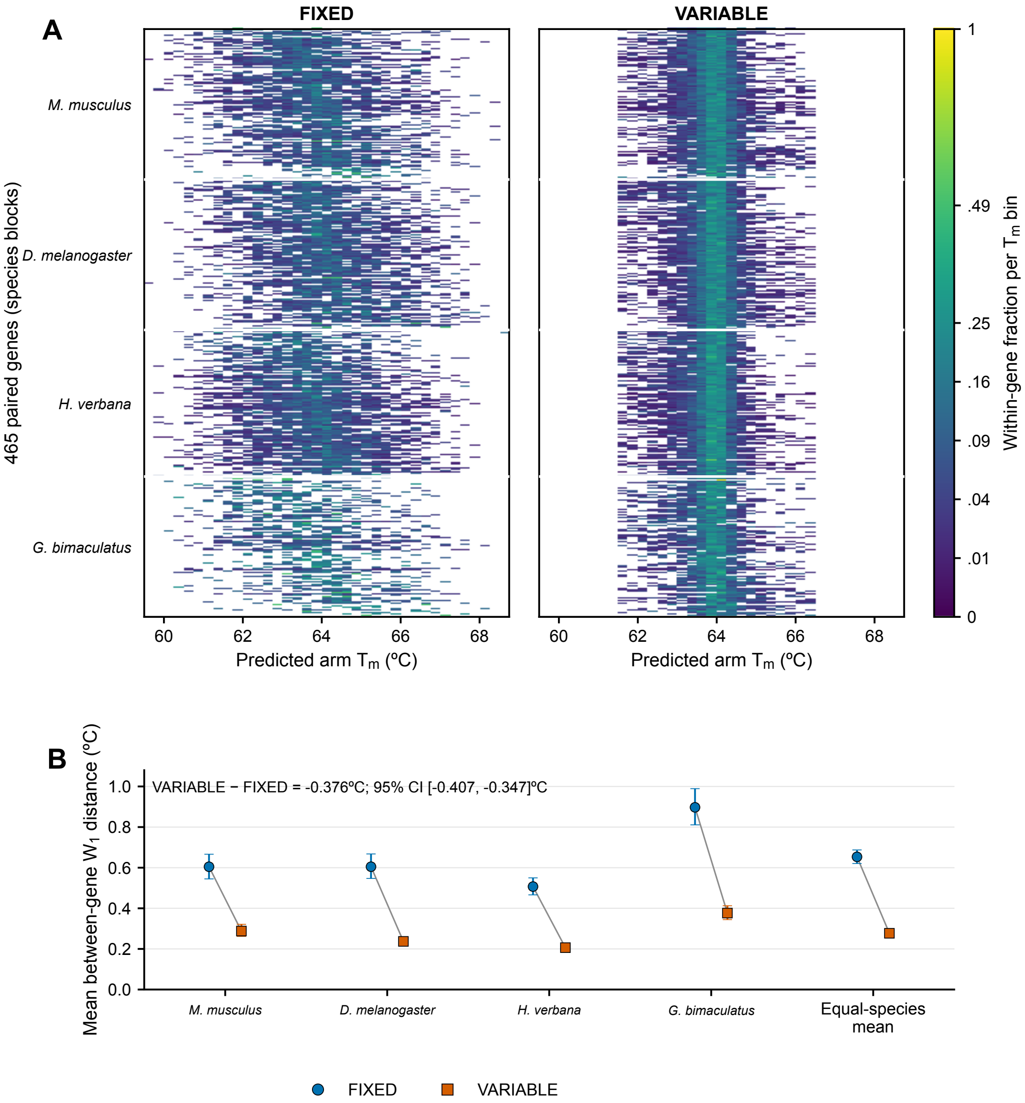


**Supplementary Figure S3.** Predicted arm-$T_m$ distributions and between-gene distribution distances under fixed- and variable-length design strategies.

(A) Heatmaps showing the distributions of predicted target-binding-arm $T_m$ values for 465 genes for which at least one non-overlapping probe pair passed all design criteria under both strategies. For each gene, the predicted $T_m$ values of both target-binding arms from all final selected probe pairs were pooled to construct a single distribution, irrespective of their P1/P2 pairing. Each row represents one gene, and each column represents a 0.25ºC $T_m$ interval. Colour intensity indicates the proportion of probe arms within each interval, calculated separately for each gene so that the proportions across each row sum to 1. Genes are grouped by species and arranged in the same order for FIXED and VARIABLE, allowing direct comparison of their $T_m$ distributions between strategies. Within each species, genes are ordered by their median $T_m$ under FIXED. Both heatmaps use identical bin edges (59.50–68.75ºC), x-axis limits and colour scales. The shared colour scale uses square-root normalisation; white indicates intervals containing no probe arms. (B) Mean 1-Wasserstein ($W_1$) distances between the gene-level arm-$T_m$ distributions represented in (A), calculated from the original $T_m$ values without binning. For each design strategy, $W_1$ distances were calculated between all pairs of distinct genes within each species, and the resulting distances were averaged within species and then across species with equal weights. Blue circles represent FIXED and vermilion squares represent VARIABLE. Error bars indicate 95% confidence intervals obtained from 5,000 paired-gene bootstrap replicates stratified by species and GC category. Grey lines connect the two strategy estimates within each group. The equal-species mean $W_1$ distance was 0.653ºC for FIXED and 0.277ºC for VARIABLE, corresponding to a difference of −0.376ºC (95% CI −0.407 to −0.347ºC) and a VARIABLE/FIXED ratio of 0.424 (95% CI 0.403–0.447). FIXED used 25/25-nt arms, 45–55% GC and a predicted arm-$T_m$ range of 55–70ºC, whereas VARIABLE used independently variable 21–29-nt arms, 40–65% GC and a predicted arm-$T_m$ range of 61.5–66.5ºC. Both strategies used the same specificity, secondary-structure and non-overlap criteria. Because the strategies differed in arm-length, GC and $T_m$ criteria, the comparison evaluates their combined effects rather than the effect of arm-length variation alone. $W_1$ quantifies differences in the location, spread and shape of empirical distributions rather than a between-gene variance component.

**Supplementary Table S3.** Complete sequences of HCR probe pairs used for whole-mount detection of *TpH* homologue transcripts in *Hirudo verbana*.

| P1 sequence (5′–3′) | P2 sequence (5′–3′) | P1 arm length (nt) | P2 arm length (nt) |
| --- | --- | --- | --- |
| GCTCGACGTaaGTTCAAGAAGAGGGGCATGTG | TGGGAAAACTCTGCAAAGCTTaaTCCTTTGCAACA | 21 | 21 |
| GCTCGACGTaaCGACAAATATCCGGCCACTGGT | AAACCGGCCAAGAAGTCACGTaaTCCTTTGCAACA | 22 | 21 |
| GCTCGACGTaaAAGGGGTCAGAGCTGTGTCTTATG | AGCAATCGGGTTCTGGTGTATaaTCCTTTGCAACA | 24 | 21 |
| GCTCGACGTaaAAGCTATCTCTGCAAATATGATTCTCC | TGGTTGCCCATGCTTGTAATTaaTCCTTTGCAACA | 27 | 21 |
| GCTCGACGTaaGGACTTCCCAAAGCTTCCCTTATT | GGCCTTGAAATAACTTTGACTGATTaaTCCTTTGCAACA | 24 | 25 |
| GCTCGACGTaaTCCATCTTGTTTGCACAGTCCGA | CCAGCGCCATATACTCTCATGaaTCCTTTGCAACA | 23 | 21 |
| GCTCGACGTaaTTCTTAAAGATATTGAGAACAGGACCG | GGTGGGTCACTTCAATTCCATaaTCCTTTGCAACA | 27 | 21 |
| GCTCGACGTaaACCCTGTTGGAGCATTCGTCC | TCCAGTTCAGCTCCGTACATGAaaTCCTTTGCAACA | 21 | 22 |
| GCTCGACGTaaCGGGTCCATATCCACAATGTTTCTC | ATCTTCCAGCTGTGGAATGTGaaTCCTTTGCAACA | 25 | 21 |
| GCTCGACGTaaAAGCATGTTGGAACGTGGTTATCA | GGCTTCCTCAAATGAATCAGTATAGAAaaTCCTTTGCAACA | 24 | 27 |
| GCTCGACGTaaGCCATCCGAAGTGTATTTCGTATCTC | ATGTGCTTCGGAAACCAAGGAaaTCCTTTGCAACA | 26 | 21 |
| GCTCGACGTaaATATGGTTTTCCAAGTTTTGGTCTC | GGTGGGATAGAGTTTAGTTAATTCTGTaaTCCTTTGCAACA | 25 | 27 |
| GCTCGACGTaaCCAGACAGAACGTGTTTGAGTT | CCAATGCTTTGTGGATTGCTGaaTCCTTTGCAACA | 22 | 21 |
| GCTCGACGTaaTGATTGGTCGTTTCCTTGACGGT | ACCAGAAGATCTGAGCTCAGTaaTCCTTTGCAACA | 23 | 21 |

Sequences are shown 5′–3′ as supplied in the FASTA; lowercase aa denotes the linker. Arm lengths exclude the split initiator and linker.

**Supplementary Table S4.** Configurable parameters and fixed computational settings of SPD v2.0.0.

| Parameter | Default / fixed value | Permitted range / options | Access / status |
| --- | --- | --- | --- |
| **Candidate generation and sequence filtering** | | | |
| Arm-length bounds | 23–27 nt | 1–36 nt; min<=max | GUI; CLI JSON |
| Arm-length symmetry | None | Fixed length via min=max only | Not in GUI; fixed |
| Gap length | 2 nt | Integer 1–8 in GUI | GUI; CLI JSON |
| Sliding step | 1 nt | Integer 1–50 in GUI | GUI; CLI JSON |
| GC bounds | 0.40–0.65 | Fractions 0–1; min<=max | GUI; CLI JSON |
| Homopolymer limit | 4 nt | Integer 2–20 in GUI | GUI; CLI JSON |
| Tandem-repeat 2-mer limit | 4 copies | Integer 2–20 in GUI | GUI; CLI JSON |
| Tandem-repeat 3-mer limit | 3 copies | Integer 2–20 in GUI | GUI; CLI JSON |
| Tandem-repeat 4-mer limit | 3 copies | Integer 2–20 in GUI | GUI; CLI JSON |
| Entropy threshold | 1.50 bits | 0–4 | GUI; CLI JSON |
| Ambiguous bases | Reject affected arm candidates | Canonical A/C/G/T only | Not in GUI; fixed |
| **Bowtie2 screening** | | | |
| Bowtie2 alignment mode | end-to-end | end-to-end or local | GUI; CLI JSON |
| Bowtie2 sensitivity | very-sensitive | very-fast/fast/sensitive/very-sensitive | GUI; CLI JSON |
| Bowtie2 report limit | -k 2 | At least 2 internally; no public control | Not in GUI; fixed |
| Bowtie2 pass rule | Mapped records <=1 | Fixed | Not in GUI; fixed |
| **Preliminary thermodynamic screening** | | | |
| Tm-first pre-screen | On | False rejected | Not in GUI; fixed |
| **BLASTN screening** | | | |
| BLASTN task | blastn-short | Other tasks supported through CLI; not exposed in GUI | Not in GUI; CLI JSON |
| BLASTN identity | 85% | 0–100% | GUI; CLI JSON |
| BLASTN query coverage | 100% | 0–100% | GUI; CLI JSON |
| BLASTN maximum loci | 1 | Integer >=1 | GUI; CLI JSON |
| BLASTN subject report limit | 10000 | Fixed | Not in GUI; fixed |
| BLASTN dust / soft masking | no / false | yes\|no; true\|false | GUI; CLI JSON |
| **Detailed thermodynamic evaluation and scoring** | | | |
| Tm acceptance range | 61.5–66.5 ºC | Ordered finite values; GUI 0–120 ºC | GUI; CLI JSON |
| Preferred Tm | 64.0 ºC | Within acceptance range | GUI; CLI JSON |
| Primer3 chemistry | 50/1.5/0.6 mM salts/dNTP; 50 nM DNA; SantaLucia 1/1 | Fixed computational setting | GUI: read-only; fixed |
| Tm score weight | 1.0 | 0–100 | GUI; CLI JSON |
| Interaction score weight | 1.0 | 0–100 | GUI; CLI JSON |
| Complexity score weight | 1.0 | 0–100 | GUI; CLI JSON |
| Structure score weight | 1.0 | 0–100 | GUI; CLI JSON |
| Interaction normalisation reference | 150 | Positive; GUI 1–100000 | GUI; CLI JSON |

| Parameter | Default / fixed value | Permitted range / options | Access / status |
| --- | --- | --- | --- |
| **Non-overlapping selection** | | | |
| Maximum selected pairs | No limit | Not user-configurable | Not in GUI; fixed |
| **Secondary-structure evaluation** | | | |
| RNAfold settings | RNAfold 2.7.2; --noPS -P DNA -T 37.00 | Specified version used | Not user-configurable in GUI |
| RNAstructure settings | Fold/efn2 6.6; DNA; 310.15 K | Matching version and thermodynamic tables required | Not user-configurable in GUI |
| Structure warning threshold | 3.0 kcal/mol | 0<=warning<=rejection | GUI; CLI JSON |
| Structure rejection threshold | 8.0 kcal/mol | Positive; >= warning | GUI; CLI JSON |
| **Execution resources** | | | |
| Tool threads | min(8, CPUs-1) | Integer >=1 if supplied | Not in GUI |
